# DUSP1 reprograms macrophages to drive adipose inflammation in obesity

**DOI:** 10.64898/2026.12.05.771378

**Authors:** Bin Qiu, Lei Zhang, Boby Matthew, Jake Kovalic, Siddharth Viswanath, Zehra Syeda, David Alagpulinsa, Ken H. Loh, Smita Krishnaswamy, Anton M. Bennett

**Affiliations:** Yale University School of Medicine, Department of Pharmacology, 333 Cedar Street, New Haven, CT 06520, U.S.A; Yale University School of Medicine, Yale Center of Molecular and Systems Metabolism, New Haven, CT 06520, U.S.A; Yale University School of Medicine, Department of Comparative Medicine, New Haven, CT 06520, U.S.A; Yale University, Computer Science Department, Yale School of Applied Science and Engineering, 17 Hillhouse Avenue, New Haven, CT 06511, U.S.A

## Abstract

The accumulation of adipose tissue (AT) macrophages (ATM) during obesity, particularly within the visceral adipose tissue, is associated with chronic inflammation, metabolic and cardiovascular diseases. Here, we identify the mitogen-activated protein kinase (MAPK) phosphatase-1 (MKP1) as the predominant metabolically responsive MKP family member upregulated in AT and ATMs of obese humans. We demonstrate that in mice macrophage MKP1 deficiency confers protection against diet-induced obesity and systemic glucose intolerance. Crown-like structures (CLS), hallmarks of chronic AT inflammation, were absent in epididymal white adipose tissue (eWAT) from high-fat diet-fed mice lacking macrophage MKP1. Consistent with this an expanded population of ATMs with a signature skewed towards anti-inflammatory characteristics emerged selectively in eWAT. Single cell RNA sequencing of ATMs identified that the expansion of obesogenic-induced lipid-associated and pro-inflammatory macrophages was constrained, whereas metabolically adaptive and pro-resolving ATMs expanded in the eWAT niche lacking macrophage MKP1. Trajectory inference analyses of ATMs in eWAT identified MKP1 as a critical kinetic driver for the persistence of pathological ATMs. These data demonstrate that macrophage MKP1 is an immunometabolic checkpoint in obesity that selectively drives eWAT inflammation and systemic metabolic disease.

## Introduction

Obesity is as a global health crisis, characterized by the pathological expansion of adipose tissue (AT) and a strong association with metabolic disorders, including type 2 diabetes and cardiovascular disease (1, 2). A central feature of obesity-induced AT remodeling is adipocyte hypertrophy, which reflects increased lipid storage and contributes to local tissue dysfunction (1, 2). Enlarged adipocytes promote hypoxia and secrete proinflammatory cytokines, creating a microenvironment that drives AT remodeling and chronic low-grade inflammation (1, 2). Total adiposity comprises of both visceral and subcutaneous depots, with the former being linked to adverse metabolic outcomes (3–5). Visceral adipose tissue (VAT) located near vital organs, exhibits a distinct pro-inflammatory secretome compared to subcutaneous fat (4, 5). Specifically, VAT secretes significantly higher levels of pro-inflammatory mediators such as IL-6, tumor necrosis factor-alpha (TNFα), monocyte chemoattractant-1 (MCP-1) and resistin, whereas subcutaneous depots exhibit higher expression of leptin and adiponectin (4, 5). These attributes render VAT a primary driver of long-term metabolic complications, such as insulin resistance, type 2 diabetes, metabolic-associated steatotic liver disease and cardiovascular pathologies (4, 5).

Obesity-driven AT remodeling is characterized by hormonal dysregulation, elevated pro-inflammatory cytokine secretion, and increased circulating free fatty acids (1, 6). Central to this pathological transition is the activation and expansion of adipose tissue macrophages (ATMs) (7, 8). In lean states, resident ATMs predominantly maintain a homeostatic, anti-inflammatory phenotype. Conversely, chronic overnutrition triggers a phenotypic shift toward a pro-inflammatory state, which exacerbates local inflammation and impairs systemic insulin sensitivity (7). VAT exhibits a more aggressive recruitment of bone marrow-derived macrophages as compared with subcutaneous depots, a phenomenon that underpins the heightened pro-inflammatory nature and adverse metabolic consequences of visceral adiposity (9). Although recognized as important features of the metabolic syndrome, the molecular signals that connect the immune and metabolic crosstalk between the AT and ATMs remains to be fully resolved (10).

The stress-responsive mitogen activated protein kinases (MAPKs) c-Jun NH_2_-terminal kinases 1 and 2 (JNK1/2) and p38α/β MAPK (p38 MAPK) have been linked to macrophage behavior on AT under metabolic conditions of metabolic stress (11, 12). Macrophage JNK1/2 promotes insulin-resistance, pro-inflammatory macrophage polarization and drives macrophage infiltration into AT but it does not affect whole body weight gain in response to obesogenic conditions (12). The role of macrophage p38 MAPK signaling in obesity is less clear, with both positive and negative effects being reported in a variety of experimental contexts (11, 13–15). It is appreciated that macrophages exist within a continuum between pro– and anti-inflammatory characteristics it remains unknown whether macrophage JNK1/2 and/or p38 MAPK alter macrophage sub-population development in the adipose niche during obesity. Thus, numerous unaddressed questions about the role of the stress-responsive MAPKs in macrophage signaling in obesity persist.

JNK1/2 and p38 MAPK are specifically dephosphorylated and inactivated by the MAPK phosphatases (MKPs) of which there are 10 active members. The MKPs play multifaceted roles in coordinating immune and metabolic homeostasis (16, 17). MKPs are upregulated and downregulated in various insulin-responsive tissues in obese mice and humans (16). However, a role for the MKPs in macrophage function in obesity remains unknown. The most extensively characterized MKP in metabolic disease and obesity is MKP1. MKP1 dephosphorylates both p38 MAPK and JNK1/2 specifically in the nucleus (18, 19). Global MKP1-deficient mice exhibit a complex innate immune profile with both pro– and anti-inflammatory features (20–22). MKP1 has also been identified as a negative regulator of body weight largely through its actions in skeletal muscle and it also negatively regulates hepatic metabolism (23–26). MKP1 expression is markedly elevated in skeletal muscle as well as in the liver and adipose tissue of obese patients (19, 23, 27). These results demonstrate a complex role for MKP1 in both innate immunity and metabolism, suggesting that MKP1 might play a unique role at the nexus between the immune and metabolic systems.

Despite these insights, the roles of MKP1 in systemic immunometabolism remain unexplored. Whether MKP1 exerts a macrophage-intrinsic role regulating chronic inflammation and/or in orchestrating AT remodeling during obesity as a nuclear integrator of both JNK1/2 and p38 MAPK remains to be defined. With the rising use of glucagon-like peptide-1 (GLP-1) receptor agonists which can precipitate dramatic and rapid weight loss understanding the mechanisms of AT remodeling are critical. Considering evidence that AT cells have a memory of their former states it will be important to understand how the mechanisms of AT remodeling affect systemic metabolism (28, 29). Querying of publicly available RNA sequencing datasets revealed that MKP1 is the most upregulated metabolically-associated MKP in AT and ATMs of obese subjects. We show that a macrophage-selective MKP1-deficient mouse is resistant to diet-induced obesity and glucose intolerance. In combination with single cell RNA sequencing and adipose tissue clearing we uncovered a role for macrophage MKP1 during obesity that drives the reprogramming of macrophage sub-populations that stimulates AT remodeling and chronic inflammation. These results demonstrate that macrophage MKP1 acts within the AT niche as a signaling node in obesity to promote immunometabolic dysfunction.

## Results

### *DUSP1* expression is upregulated in adipose tissue and adipose tissue macrophage sub-populations in obesity

Previous studies have shown that MKP1 expression is elevated in adipose tissue (AT) and peripheral blood mononuclear cells in obese non-diabetic individuals (27). To define the transcriptional landscape of the dual-specificity phosphatase (*DUSP*) family in AT we analyzed public bulk RNA-sequencing datasets comparing AT from healthy (BMI: 18.5 – 25) and obese (BMI > 30) cohorts using the Adipose Tissue Knowledge Portal (30). Consistent with a prior report, *DUSP1* (encoding MKP1) was significantly upregulated in the AT of obese individuals in two independent datasets, with the same trend in the third (31–33) (Figure 1A-C). Given the central role of adipose tissue macrophages (ATMs) in driving chronic inflammation, we next sought to determine whether increased *DUSP1* gene expression occurred in distinct macrophage sub-populations within AT. We interrogated a single-cell RNA sequencing (scRNA-seq) dataset of human AT from healthy and obese individuals (34), which comprises of seven distinct macrophage sub-populations (Figure 1D). In obese individuals, there is an expansion of pro-inflammatory macrophages (IM), lipid-associated macrophages (LAMs) and circulating monocytes (Mo) (Figure 1D). Profiling of the DUSP family revealed that *DUSP1* and *DUSP2* were the most prominently upregulated *DUSP* family members across multiple ATM populations (Supplemental Figure 1). *DUSP2* (PAC-1) is primarily restricted to hematopoietic lineages and it does not play a major role in metabolic regulation (16, 35). In contrast, *DUSP1* has well-established functions in both metabolic and immune signaling (16, 20, 23–26). *DUSP1* expression was significantly induced in several myeloid subpopulations, including IM, Mo-1, Neu, LAM and nc-Mo in obese AT (Figure 1E–K and Supplemental Figure 1). These findings identify *DUSP1* as the predominant metabolically-associated *DUSP* family member upregulated in both AT and ATMs during obesity, suggesting it may serve as a key modulator of macrophage-driven AT metainflammation.

**Figure 1.**
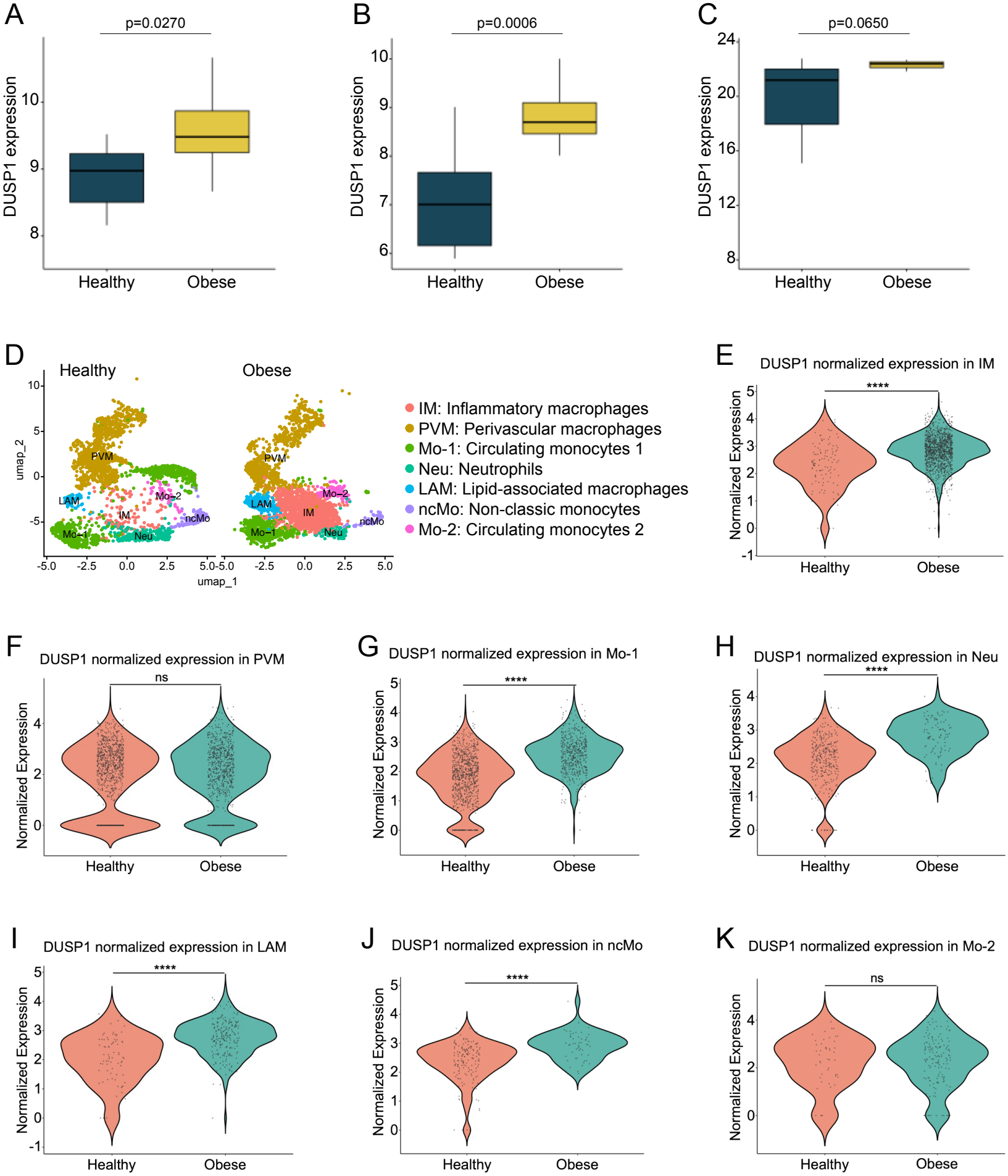
*DUSP1* is the predominant upregulated *DUSP* in macrophages in obese human white adipose tissue. (**A–C**) Transcriptional profiling of *DUSP1* in adipose tissue (AT) of healthy and obese individuals. Data were visualized via the Adipose Tissue Knowledge Portal using bulk RNA-sequencing datasets from (**A**) GSE64567 derived from subcutaneous adipose tissue (sAT), (**B**) GSE88837 and (**C**) PMID: 28123940 from visceral AT (vAT), respectively. (**D–K**) scRNA-seq dataset (GSE156110) derived from the sAT of healthy and obese individuals. (**D**) UMAP visualization of the major macrophage sub-populations in healthy and obese individuals. (**E–K**) Single-cell analysis of *DUSP1* gene expression levels compared between healthy and obese individuals across the identified macrophage clusters.

### Macrophage-specific MKP1 deficiency confers resistance to diet-induced obesity and glucose homeostatic dysfunction

Based on our observation that *DUSP1* is the most highly upregulated metabolically-associated DUSP family member in multiple macrophage subpopulations we next sought to define the role of macrophage MKP1 in systemic obesity-induced immunometabolism. We generated macrophage-specific MKP1-deficient mice (MKP1-MacKO) by crossing MKP1-flox/flox (*Mkp1^fl/fl^*) mice with LysM-Cre transgenic lines (26, 36). qPCR analysis of bone marrow-derived macrophages (BMDMs) confirmed a significant reduction in *Dusp1* mRNA levels in MKP1-MacKO mice compared with *Mkp1^fl/fl^* controls (Supplemental Figure 2A). Screening of various tissues demonstrated that *Dusp1* expression was also significantly reduced in the spleen, a macrophage-rich organ (37). In contrast, *Dusp1* mRNA levels remained unchanged in the liver, brain, epididymal white adipose tissue (eWAT), brown adipose tissue (BAT), and skeletal muscles (gastrocnemius (GA), and tibialis anterior (TA)) (Supplemental Figure 2A). A modest reduction of *DUSP1* mRNA expression in the heart was observed but it was not significant (Supplemental Figure 2A). Immunoblotting further confirmed the deletion of MKP1 protein in MKP1-MacKO BMDMs, that was accompanied by increased phosphorylation of its MAPK substrates, p38 MAPK and JNK, but not ERK (Supplemental Figure 2B–F). These results validate the efficacy and functional impact of macrophage-specific MKP1 deletion.

To assess the impact of macrophage MKP1 on metabolism, we monitored body weight in *Mkp1^fl/fl^* and MKP1-MacKO mice maintained on a standard chow diet (Supplemental Figure 3A). MKP1-MacKO mice exhibited significantly lower body weights from 8 to 20 weeks of age (Supplemental Figure 3B and C). Although body composition analysis at 20 weeks showed no significant differences in total fat or lean mass (Supplemental Figure 3D and E), the weight of epididymal white adipose tissue (eWAT) was significantly reduced in MKP1-MacKO mice (Supplemental Figure 3H). Whereas the weights of the liver, subcutaneous white adipose tissue (sWAT), and brown adipose tissue (BAT) remained comparable between genotypes (Figures 3F, G and I). To determine whether macrophage MKP1 modulates glucose homeostasis we subjected mice at 16-17 weeks of age to glucose tolerance tests (GTT) and insulin tolerance tests (ITT). MKP1-MacKO mice displayed a modest improvement in glucose tolerance, as evidenced by lower blood glucose levels and reduced area under the curve (AUC) during the GTT (Supplemental Figures 3J and K). At 17 weeks of age, an ITT showed that both genotypes exhibited similar initial glucose-lowering responses (Supplemental Figures 3L and M).

Given the reduction in eWAT mass observed in MKP1-MacKO mice (Supplemental Figure 3H), we sought to determine whether macrophage-specific MKP1 deficiency influences adipocyte morphology. A distinct shift toward smaller adipocyte size in both sWAT and eWAT depots of MKP1-MacKO mice was observed (Supplemental Figures 4A and D). In sWAT, the mean adipocyte surface area was significantly reduced in MKP1-MacKO mice (Supplemental Figure 4B), consistent with an enrichment of small adipocytes (<500μm^2^) (Supplemental Figure 4C). Since total sWAT mass remained comparable between genotypes, this shift in size distribution suggests an increase in adipocyte number. In eWAT, although the reduction in total depot weight was evident in MKP1-MacKO as compared with *Mkp1^fl/fl^* littermates, the average adipocyte area did not reach statistical significance between genotypes (Supplemental Figure 4E). However, the frequency distribution analysis demonstrated a significantly higher proportion of small adipocytes (<500μm^2^) in MKP1-MacKO mice as compared with *Mkp1^fl/fl^* littermates (Supplemental Figure 4F), revealing increased morphological heterogeneity and a relative resistance to age– and/or nutrient-associated adipocyte hypertrophy. Collectively, these findings demonstrate that macrophage MKP1 deficiency limits nutrient– and age-associated adipocyte hypertrophy.

To evaluate the impact of macrophage MKP1 on diet-induced obesity, MKP1-MacKO mice and *Mkp1^fl/fl^* littermates were subjected to a high-fat diet (HFD) feeding (Figure 2A). MKP1-MacKO mice exhibited a marked resistance to weight gain, with significant divergence in body weight observed as early as 4 weeks post-HFD initiation (Figure 2A and B). Following 12 weeks of HFD feeding MKP1-MacKO mice maintained a significantly lower total body weight as compared with *Mkp1^fl/fl^* littermates (Figure 2C). Body composition analysis revealed that this reduced weight was associated with a significant decrease in adiposity, coupled with an increase in lean mass (Figure 2D and E). Consistent with the whole-body phenotype, the weights of key metabolic organs, including the liver, sWAT, eWAT and BAT were significantly reduced in MKP1-MacKO mice as compared with *Mkp1^fl/fl^* littermates (Figures 2F –I). To investigate possible whole-body metabolic effects, we subjected MKP1-MacKO and *Mkp1^fl/fl^* littermates (8-weeks-of-age) to 6-weeks of HFD feeding followed by metabolic calorimetry. We found that MKP1-MacKO mice exhibited an equivalent level of energy expenditure, food consumption and locomotor activity as compared with *Mkp1^fl/fl^* littermates (Supplementary Figure 5). Given the possibility that microglia are likely to have MKP1 also deleted these equivalent metabolic characteristics between *Mkp1^fl/fl^* and MKP1-MacKO littermates argue against a central role for MKP1 deletion in the resistance to HFD-induced obesity. We next assessed whether the loss of macrophage MKP1 preserves glucose homeostasis under HFD. Glucose tolerance tests were performed at 7 weeks of HFD (Figure 2A). MKP1-MacKO mice demonstrated improved glucose clearance, evidenced by significantly lower blood glucose levels at 90 and 120 min and a reduced area under the curve (AUC) (Figure 2J and K). During ITT at 8 weeks of HFD feeding (Figure 2A) a comparable glucose-lowering response was observed between both genotypes (Figure 2L and M). These data indicate that macrophage-specific MKP1 deficiency attenuates adiposity, limits fat accumulation across multiple depots which is associated with improved glucose homeostasis.

**Figure 2.**
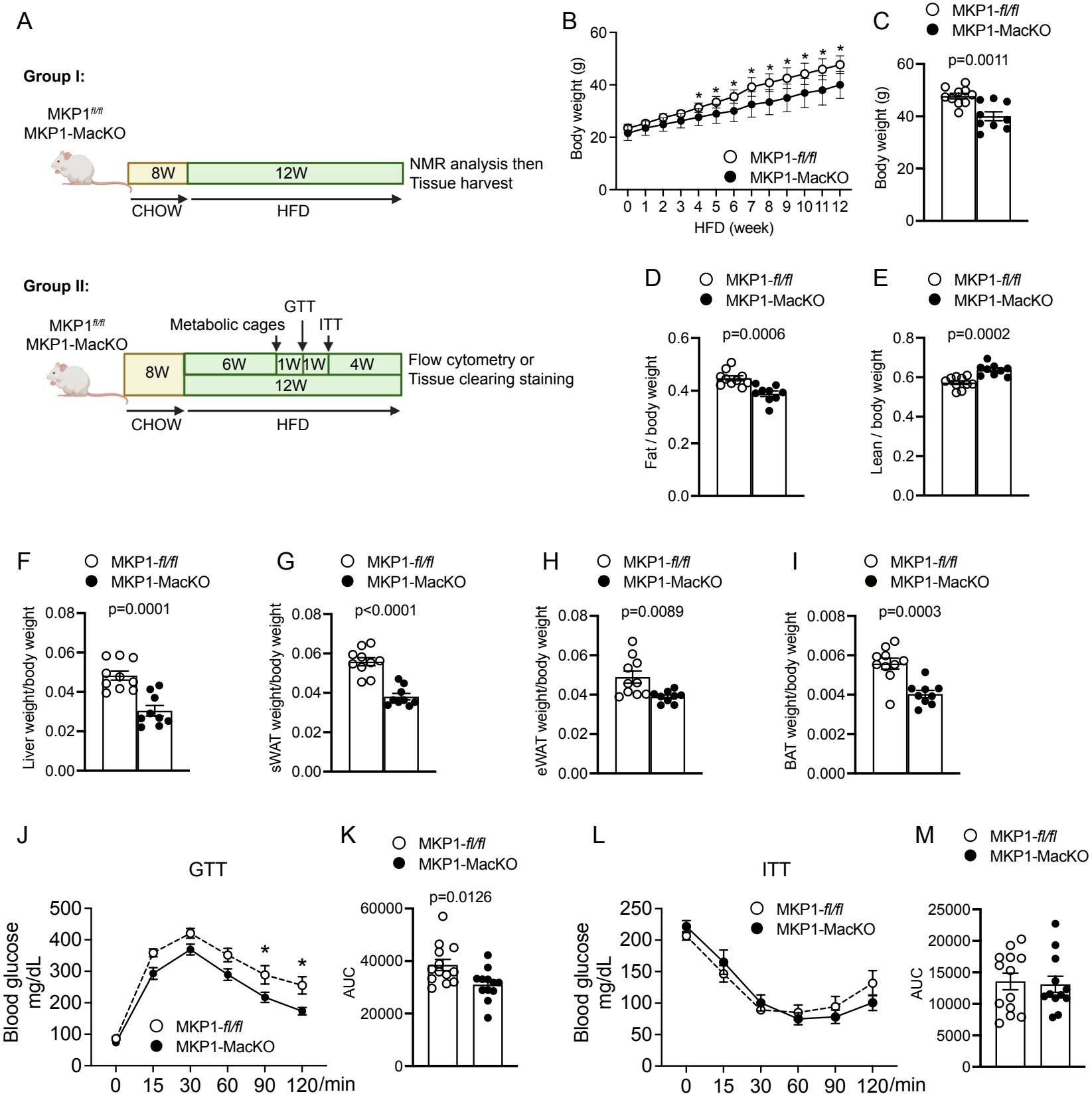
Resistance to diet-induced obesity in MKP1 macrophage-deficient mice. (**A**) Schematic representation of experimental protocols for mice fed a high fat diet (HFD) for 12 weeks starting from 8 weeks of age. (**B**) Growth curve of male *Mkp1^fl/fl^* and MKP1-MacKO mice fed a HFD for 12 weeks starting from 8 weeks of age. (**C**) Final body weight at 12 weeks of HFD diet feeding. (**D** and **E**) Body composition after 12 weeks of HFD diet feeding, shown as (**D**) fat mass/body weight ratio and (**E**) lean mass/body weight ratio. (**F–I**) Organ weight-to-body weight ratios after 12 weeks of HFD diet feeding; (**F**) liver, (**G**) subcutaneous white adipose tissue (sWAT), (**H**) epididymal white adipose tissue (eWAT) and (**I**) brown adipose tissue (BAT). Data in (**B–I**) are presented as mean ± SEM from 10 *Mkp1^fl/fl^* and 9 MKP1-MacKO mice. (**J**) Glucose tolerance test (GTT) was performed after 7 weeks of HFD diet feeding. (**K**) Quantification of the GTT response shown in (**J**), presented as area under the curve (AUC). (**L**) Insulin tolerance test (ITT) was performed after 8 weeks of HFD diet feeding. (**M**) Quantification of the ITT response shown in (**L**), presented as AUC. Data in (**J–M**) are presented as mean ± SEM from 13 *Mkp1^fl/fl^* and 12 MKP1-MacKO mice. p-values in (**B, J** and **L**) were calculated using two-way ANOVA; p-values in (**C–I, K** and **M**) were determined by unpaired Student’s t-test. *, represented p < 0.05.

### MKP1-MacKO mice exhibit reduced adiposity and enhanced lipolytic capacity in eWAT

Consistent with the observed reduction in overall adiposity, histological examination of the liver revealed that MKP1-MacKO mice were protected from HFD-induced hepatic steatosis (Supplemental Figure 6A). Given that adipose tissue is the primary tissue for lipid storage during excessive nutrient load (38), we examined the morphology of sWAT and eWAT under HFD conditions (Figure 3). Quantitative analysis confirmed that MKP1-MacKO mice were resistant to HFD-induced adipocyte hypertrophy, displaying significantly smaller mean adipocyte areas in both depots (Figures 3A, B and D, E). In sWAT, MKP1-MacKO mice showed a marked enrichment of adipocytes <1000μm^2^, whereas adipocytes from control mice were predominantly distributed between 1000 – 2000μm^2^ (Figure 3C). A similar shift was observed in eWAT, where the absence of macrophage MKP1 prevented the emergence of very large adipocytes (>4000μm^2^) that were prevalent in control mice fed an HFD diet (Figure 3F).

To explore the mechanism underpinning the reduced adiposity, we investigated the lipolytic program, the primary catabolic pathway for mobilizing stored triglycerides (39). Under HFD conditions, the mRNA expression levels of key lipolytic enzymes (*Atgl*, *Hsl* and *Mgl*) in sWAT were comparable between genotypes (Figure 3G – I). In contrast, MKP1-MacKO mice exhibited a significant induction of *Atgl* and *Hsl* in eWAT (Figure 3J and K), while *Mgl* expression was downregulated (Figure 3L). Given that ATGL catalyzes the rate-limiting step of lipolysis and HSL possesses broad substrate specificity that can compensate for terminal monoglyceride lipase activity (39), we validated these findings at the protein level. Immunoblotting confirmed significantly elevated ATGL and HSL protein expression in the eWAT of HFD-fed MKP1-MacKO mice as compared with controls (Figures 3M – O). Collectively, these findings indicate that HFD-fed macrophage-specific MKP1 deficient mice exhibit a robust lipolytic program selectively in eWAT, which likely contributes to the reduced adipocyte hypertrophy and may prevent excessive secondary lipid accumulation in peripheral tissues, such as the liver.

### Macrophage MKP1 deficiency alleviates HFD-induced adipose tissue inflammation and macrophage infiltration

To evaluate the inflammatory status of AT in MKP1-MacKO mice, we examined the expression of pro– and anti-inflammatory cytokines. In sWAT, the mRNA expression of *Il1β*, *Il2*, *Il4*, *Il6*, *Il13*, *Tnfα* and *Tgfβ* in HFD-fed MKP1-MacKO mice were all unchanged as compared with *Mkp1^fl/fl^* mice (Figure 4A – D and F – H). HFD-induced upregulation of *Il10* in *Mkp1^fl/fl^* mice which was inhibited in MKP1-MacKO mice (Figure 4E). In eWAT, the induction of multiple pro-inflammatory cytokines, including *Il6*, *Tnfα*, and *Tgfβ*, were markedly attenuated in MKP1-MacKO mice (Figures 4I – P). There was little immunohistochemical staining for CD68⁺cells revealing the presence of crown-like structures (CLSs), macrophages clustering around necrotic adipocytes (40, 41), in the sWAT of HFD-fed *Mkp1^fl/fl^* mice (Supplemental Figure 6B). In contrast, CLSs were prominently visualized in the eWAT of HFD-fed *Mkp1^fl/fl^* mice and were absent in the eWAT of MKP1-MacKO mice (Figure 5A), consistent with the interpretation of a marked reduction in eWAT inflammation in these mice.

**Figure 3.**
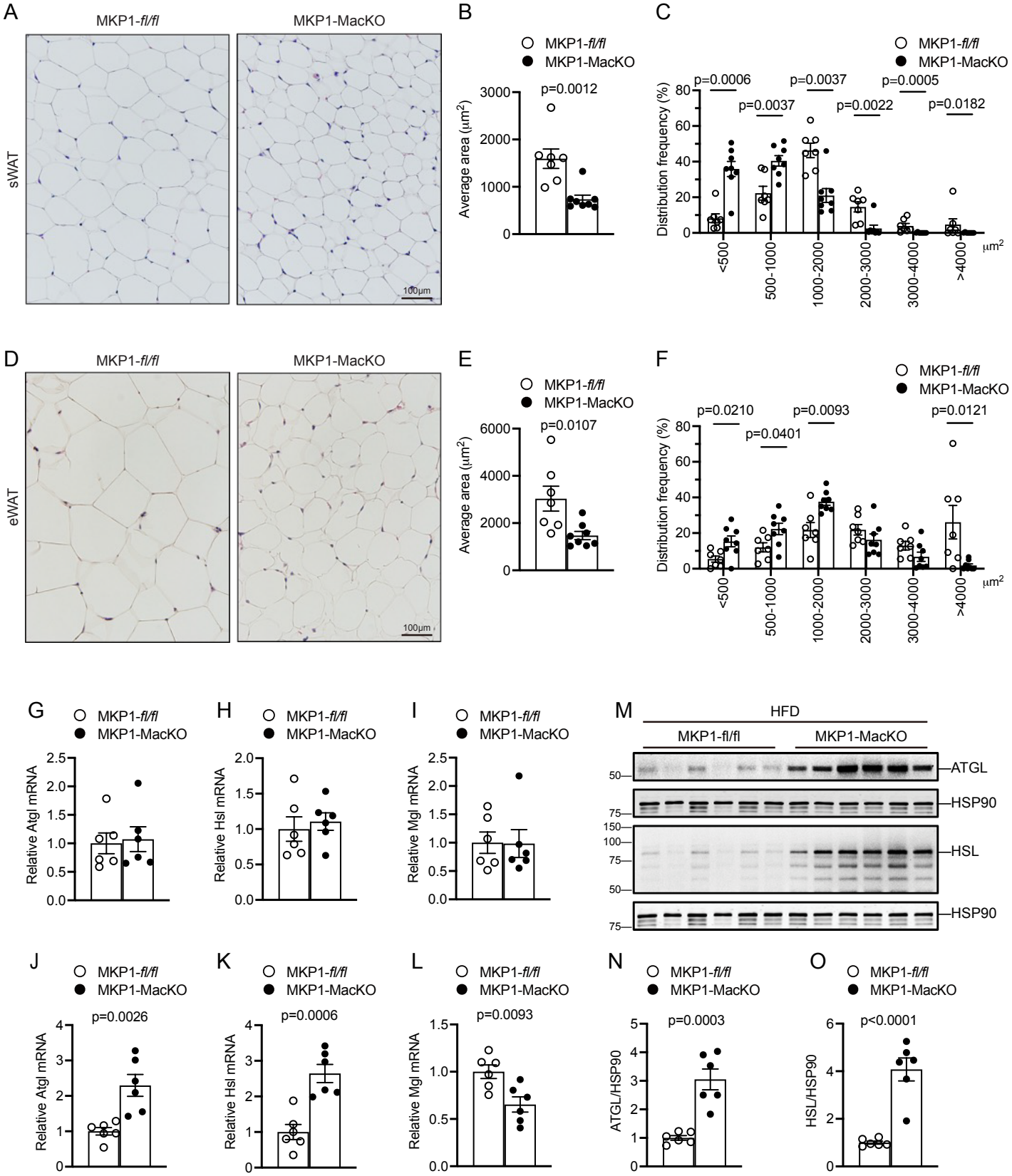
Reduced white adipocyte size and increased eWAT lipolysis in high fat diet-fed MKP1 macrophage-deficient mice. White adipose tissue analysis from male *Mkp1^fl/fl^* and MKP1-MacKO mice after 12 weeks of HFD diet feeding. (**A**) Representative histological images of subcutaneous white adipose tissue (sWAT). (**B**) Average adipocyte size and (**C**) distribution frequency of adipocyte sizes quantified from H&E images. (**D**) Representative histological images of epididymal white adipose tissue (eWAT). (**E**) Average adipocyte size and (**F**) distribution frequency of adipocyte sizes quantified from H&E images. Data in (**B, C, E** and **F**) are presented as mean ± SEM based on measurements from three images per mouse from 7 *Mkp1^fl/fl^* and 8 MKP1-MacKO mice. p-values in (**B, C** and **F**) were determined by Mann-Whitney test; p-values in (**E**) were determined by unpaired Student’s t-test. (**G–L**) mRNA expression levels of *Atgl*, *Hsl* and *Mgl* in sWAT (**G–I**) and eWAT (**J–L**) from HFD-fed *Mkp1^fl/fl^* and MKP1-MacKO mice. (**M**) Immunoblot of ATGL and HSL protein expression, with HSP90 expression as a loading control in the eWAT from 12-weeks of HFD feeding. (**N** and **O**) Densitometric quantification of immunoblot from (**M**). Data are presented as mean ± SEM from 6 mice per genotype. p-values in (**G–H, J–K, N–O**) were determined by unpaired Student’s t-test; p-values in (**I**) were determined by Mann-Whitney test.

**Figure 4.**
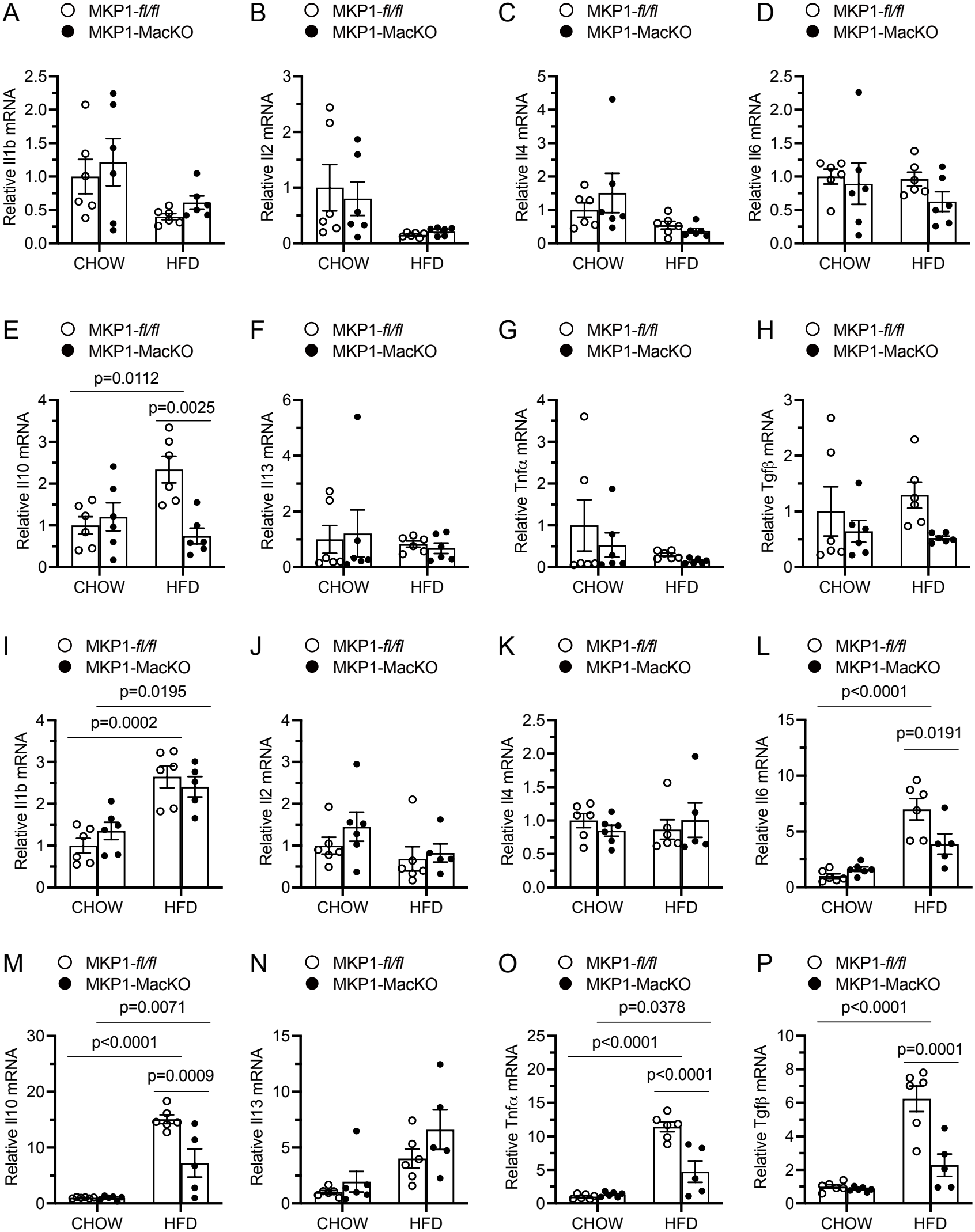
Reduced eWAT inflammation in high fat diet-fed MKP1 macrophage-deficient mice. mRNA expression levels of inflammatory cytokines in sWAT (**A–H**) or eWAT (**I–P**) from chow– and HFD-fed *Mkp1^fl/fl^* and MKP1-MacKO mice. Data in (**A–H**) are presented as mean ± SEM from 6 mice per group. Data in (**I–P**) are presented as mean ± SEM from 6 mice for chow and HFD-fed *Mkp1^fl/fl^*, 6 mice for chow-fed MKP1-MacKO and 5 mice for HFD-fed MKP1-MacKO. p-values were calculated using two-way ANOVA.

**Figure 5.**
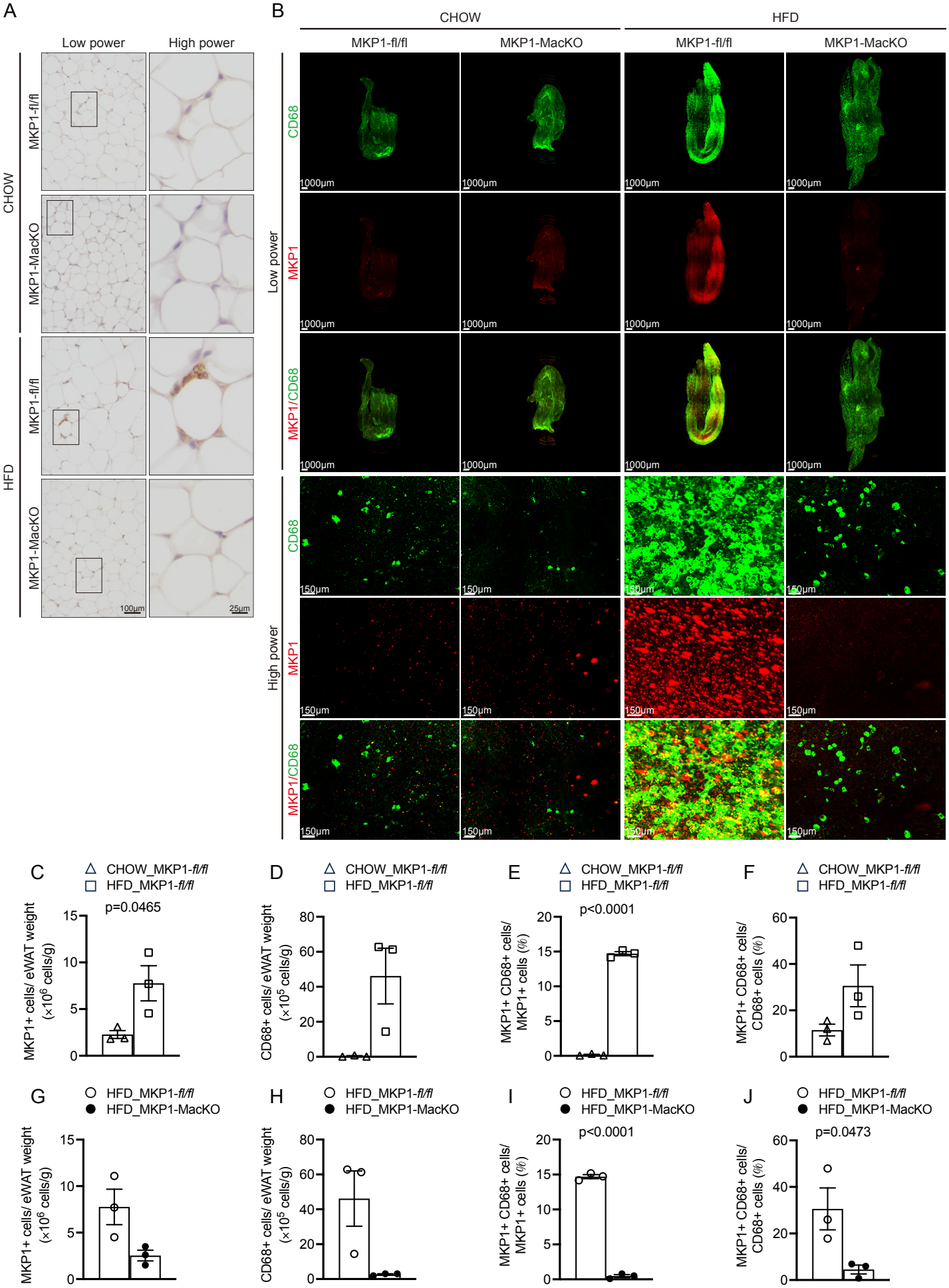
Macrophage MKP1 deficiency in HFD-fed mice attenuates adipose tissue macrophage infiltration and accumulation of crown-like structures. (**A**) Representative immunohistochemical staining of CD68 in eWAT sections from *Mkp1^fl/fl^* and MKP1-MacKO mice fed either a chow– or HFD. Scale bars = 100 μm (low power panel) and 25 μm (high power panel). (**B**) Representative 3D projection images of eWAT from *Mkp1^fl/fl^* and MKP1-MacKO mice fed either a chow or HFD, visualized via the Adipo-Clear whole-tissue clearing method, highlighting the spatial distribution of MKP1 (red) and CD68 (green). See also VideoS1 and S2 in Supplemental Materials. Scale bar = 1,000 μm (low power panel) and 150 μm (high power panel). (**C–J**) Quantification of MKP1-positive and CD68-positive cell numbers derived from 3D Adipo-Clear images using Imaris software. Data in (**C–J**) are presented as mean ± SEM from 3 mice per genotypes. p-values in (**C, E–G** and **I – J**) were determined by unpaired Student’s t-test; p-values in (**D and H**) were determined by Mann-Whitney test.

To visualize the expression of MKP1 and infiltration of pro-inflammatory macrophages in eWAT at the whole-tissue level, we employed the Adipo-Clear tissue clearing and immunofluorescence coupled with three-dimensional light-sheet microscopy (42, 43). Three-dimensional reconstructions confirmed that while CD68⁺ cells were scarce under chow diet, HFD-fed mice induced a dramatic infiltration of CD68⁺ cells in *Mkp1^fl/fl^* mice (Figure 5B, D and Supplementary Video 1). Consistent with the histological staining, the accumulation of CD68⁺ cells were reduced in HFD-fed MKP1-MacKO mice as compared with *Mkp1^fl/fl^* mice (Figure 5B, H and Supplementary Video 2). Notably, MKP1 protein expression itself was robustly induced by HFD in the eWAT of *Mkp1^fl/fl^* mice, specifically co-localizing with CD68^+^ macrophages (Figure 5B – F and Supplementary Video 1). This induction was ablated in MKP1-MacKO mice (Figure 5B, G – J and Supplementary Video 2). Collectively, these findings demonstrate that MKP1 is induced in ATMs within the AT niche during overnutrition, and its upregulation correlates with the recruitment of macrophages and the propagation of a chronic inflammatory state in WAT.

### Macrophage MKP1 deficiency skews macrophage polarization and attenuates eWAT inflammation in obesity

ATMs are pivotal regulators of adipocyte homeostasis and systemic insulin sensitivity, adopting distinct functional states in response to metabolic cues (40, 41). To characterize the impact of MKP1 deficiency on ATM heterogeneity, we employed a multi-color flow cytometry gating strategy (Supplementary Figure 7). Within the total CD45⁺ leucocyte population, neutrophils were excluded via Ly6G⁻ Ly6C⁺ selection. ATMs were then defined as F4/80^+^ CD11b^+^ double-positive cells. To further delineate their functional polarization, this parent population was partitioned into CD11c^+^ pro-inflammatory and CD206^+^ anti-inflammatory subsets (Supplementary Figure 7).

Under chow diet-fed conditions, while the total macrophage number within sWAT was comparable between genotypes (Figures 6A and B), MKP1-MacKO mice exhibited a significant enrichment of CD206⁺ anti-inflammatory macrophages (Figures 6A and D), whereas the CD11c⁺ pro-inflammatory population remained unchanged (Figure 6C). In contrast, no significant baseline differences in macrophage number or polarization were observed in the eWAT of chow-fed mice (Figures 6F – H). Under conditions of HFD feeding, the impact of macrophage MKP1 deficiency was more pronounced. In sWAT of HFD fed MKP1-MacKO mice a trend toward reduced total macrophage number infiltration was noted (Figures 6I and J), with no marked alterations in polarization markers (Figures 6K and L). However, in eWAT MKP1-MacKO mice displayed a significant reduction in total ATM infiltration (Figures 6M and N). Notably, this was accompanied by a significantly diminished number of CD11c⁺ pro-inflammatory macrophages (Figures 6M and O), while the proportion of CD206⁺ anti-inflammatory macrophages were significantly elevated (Figures 6M and P). These findings demonstrate that MKP1 is a key regulator of ATM polarization and recruitment during obesity, particularly within the eWAT, where its deficiency fosters a more favorable, anti-inflammatory immune environment within the AT niche.

**Figure 6.**
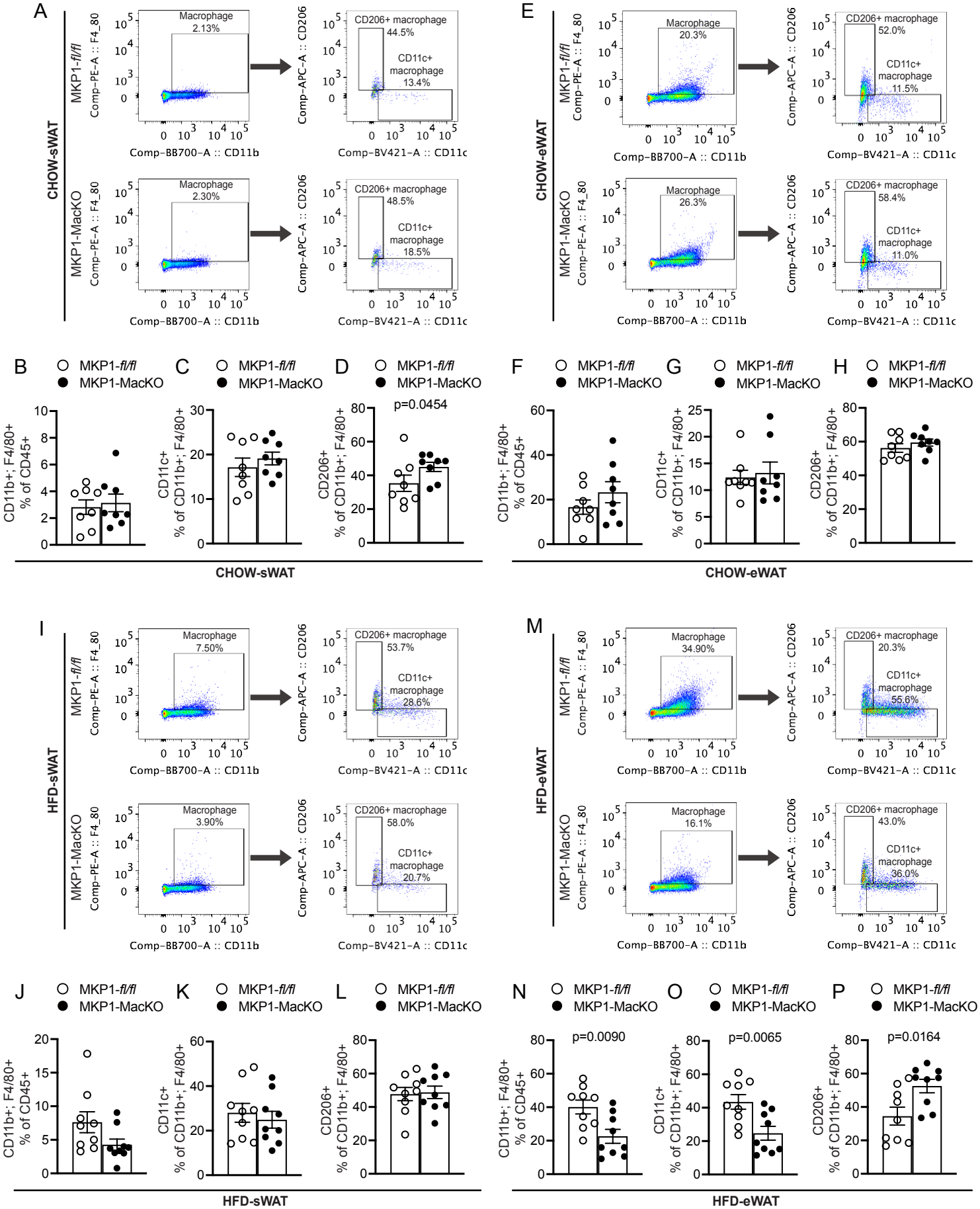
MKP1 macrophage-deficient mice fed a HFD exhibit skewed polarization of ATMs in eWAT. (**A, E, I** and **M**) Representative flow cytometry plots of stromal vascular fraction cells isolated from sWAT or eWAT of chow– and HFD-fed *Mkp1^fl/fl^* and MKP1-MacKO mice. Macrophage populations were identified as CD11b^+^ F4/80*^+^* double-positive cells, pro-inflammatory and anti-inflammatory macrophage subsets were defined as CD11c^+^ and CD206^+^ populations, respectively. (**B, F, J** and **N**). Quantification of CD45^+^ immune cells corresponding to (**A, E, I** and **M**), respectively. (**C, G, K** and **O**) Quantification of CD11c^+^ pro-inflammatory macrophages corresponding to (**A, E, I** and **M**), respectively. (**D, H, L** and **P**) Quantification of CD206^+^ anti-inflammatory macrophages corresponding to (**A, E, I** and **M**), respectively. Data in (**B–D** and **F–H**) are presented as mean ± SEM from 8 mice per genotype. Data in (**J–L** and **N–P**) are presented as mean ± SEM from 9 mice per genotype. p-values in (**D, F** and **G**) were determined by Mann-Whitney test; p-values in (**B, C, H, J–L** and **N–P**) were determined by unpaired Student’s t-test.

### MKP1 promotes lipid-handling and anti-inflammatory ATM subpopulations

MKP1-MacKO mice fed a HFD diet exhibited reduced expression of pro-inflammatory cytokines accompanied by a re-programming of ATM sub-populations away from a pro-inflammatory state selectively in eWAT (Figures 4 and 6). The eWAT niche in obesity is complex and harbors highly heterogeneous and context-dependent ATM sub-populations (40, 41, 44). To further define how macrophage MKP1 modulates ATM immunological behavior within the eWAT niche we performed single-cell RNA sequencing (scRNA-seq) on ATMs isolated from the eWAT of HFD-fed *Mkp1^fl/fl^* and MKP1-MacKO mice. ATMs were FACS sorted to identify live CD45⁺ CD11b⁺ cells (Supplemental Figure 8). Unsupervised clustering visualized via two-dimensional UMAP projection identified 13 distinct cell clusters (Supplemental Figures 9A – C). We focused our analysis on the macrophage clusters to evaluate the impact of MKP1 on macrophage identity and functional output. Consistent with the systemic metabolic protection observed in our MKP1-MacKO model, loss of macrophage MKP1 triggered a profound restructuring of the ATM landscape, characterized by the expansion of homeostatic and metabolically adaptive niches. Specifically, Cluster 1 represented *Lyve1⁺* homeostatic macrophages, marked by genes associated with tissue repair and immune tolerance (*Mrc1*, *Klf4*, *Clec10a*) (45, 46) (Supplementary Figures 9A – C). Furthermore, Cluster 6, which exhibited high mitochondrial activity (*mt-Co2*, *mt-Co3*) (47) and stress-responsive lncRNAs (*Malat1*, *Neat1*) (48) was enriched in MKP1-MacKO eWAT, suggesting an enhanced capacity for metabolic adaptation in the absence of MKP1 (Supplementary Figures 9A – C). Cluster 8 was identified as a heterogeneous myeloid population exhibiting dual pro-inflammatory and immunomodulatory signatures (Supplementary Figures 9A – C). In contrast, MKP1 deficiency effectively constrained the expansion of pro-inflammatory and pathological macrophage subsets that typically dominate the obese eWAT. Clusters 2 through 5, which collectively represent the primary inflammatory populations of the tissue, were reduced in MKP1-MacKO mice (Supplementary Figures 9A – C). This reduction included the lipid-associated macrophage (LAM) population (Cluster 2; *Trem2, Cd9, Fabp4, Cd36, Lpl*) (46, 49–52) and a classical pro-inflammatory subset (Cluster 3) defined by *Itgax* (CD11c) (53) expression and genes related to inflammation (*Il1b*, *Il6*) (54, 55), lipid metabolism (*Lpl*) (51), and matrix remodeling (*Mmp12*) (56). Additionally, complement-rich immunomodulatory macrophages (Cluster 4; *C1qa/b/c*, *Pf4*, *Igf1*) (57–59) and signaling-active cells involved in complement activation and inflammatory modulation (Cluster 5; *C9*, *Cpb2*, *Pde4c*) (60–63) were markedly reduced in the MKP1-MacKO eWAT. Other subsets, including NK-like cells (Cluster 9) and regulatory cells with adhesive/migratory phenotypes (Cluster 11), also represented the landscape of macrophage sub-population re-wiring. Whilst, clusters associated with proliferation (Cluster 7), mesenchymal-like features (Cluster 12), and *Ccr7^+^* migratory antigen presentation (Cluster 13) remained unchanged between genotypes. Collectively, these transcriptomic findings align with our data demonstrating that macrophage MKP1 is critical for promoting a pro-inflammatory eWAT state that correlates with the deleterious reprogramming of ATMs in eWAT of HFD-fed mice (Figures 3 – 6). By restraining the accumulation of pathological ATM subsets and promoting a reciprocal expansion of tissue-protective, lipid-handling niches, macrophage MKP1 deficiency preserves the functional integrity of eWAT during chronic overnutrition.

### Single cell manifold embedding resolves a functional redistribution toward pro-resolving ATM niches in MKP1-MacKO eWAT

In conventional single-cell RNA sequencing analysis method employed (Supplemental Figure 9), cells from different conditions are pooled together and grouped based on their gene expression profiles using principal component analysis (64). Clusters are identified, followed by differential gene expression analysis (64). A limitation of this approach is that not all cells within a population are equally affected by an experimental condition. Thus, the effects observed in experimental condition-affected cells can be diluted by unaffected cells, potentially masking subtle but important differences. To mitigate this limitation, we applied a manifold learning algorithm approach that accounts for changes in the cell itself in addition to accounting for the state of neighboring cells thereby providing less bias through ambiguous effects of other cells in the population (65). To accomplish this, we employed 3D PHATE visualization, a manifold-learning algorithm designed to preserve both local and global cellular relationships (65). Following quality control, a total of 6,729 high-quality cells (3701 from *Mkp1^fl/fl^* and 3028 from MKP1-MacKO) were retained for downstream analysis. This high-resolution mapping identified 16 distinct clusters, visualized using 2D GAGA embeddings (Figure 7A). We focused our analysis on the macrophage-centric clusters to evaluate how macrophage MKP1 deficiency reshapes macrophage identity and functional output under metabolic stress. Based on their unique transcriptional signatures, 15 clusters were grouped into specific functional modules (Figures 7B – E, Supplemental Figures 10 – 11 and an interactive Supplementary Additional File 1). In eWAT tissue of MKP1-MacKO mice, we observed a significant expansion of clusters dedicated to lipid homeostasis and inflammation resolution (Figures 7B – E and Supplemental Figures 10 and 11). Cluster 0 exhibited a specialized lipid-handling profile, characterized by the upregulation of mitochondrial and lipid metabolic genes, including the mt-Nd family (*mt-Nd5, mt-Nd4l, mt-Nd6* and *mt-ATP8*) (66–68), *Fabp4* (49), and *Scd1* (69, 70). This signature reflects an enhanced capacity for oxidative phosphorylation and fatty acid processing, defining a metabolically active population geared toward lipid clearance. Cluster 1 exhibited a transcriptional profile of early-response anti-inflammatory macrophages, characterized by the expression of rapid transcriptional activators and anti-inflammatory factors (*Egr1* (71, 72), *Gas6* (73–76), *Zfp36* (77, 78), *Folr 2* (79, 80), *Ier3* (81), and *Maf* (82, 83)), suggesting a heightened readiness for terminating inflammatory signaling and restoring homeostasis. Furthermore, Cluster 5 represented a transitional population bridging inflammatory activation and tissue remodeling. Marked by *Thbs1* (84–86), *Chil3* (87), *Tmsb10* (88), and *Ccr2* (89–91), the enrichment of Cluster 5 highlights a pivotal functional shift, where ATMs are diverted from pathological persistence toward a regulatory and reparative phenotype.

**Figure 7.**
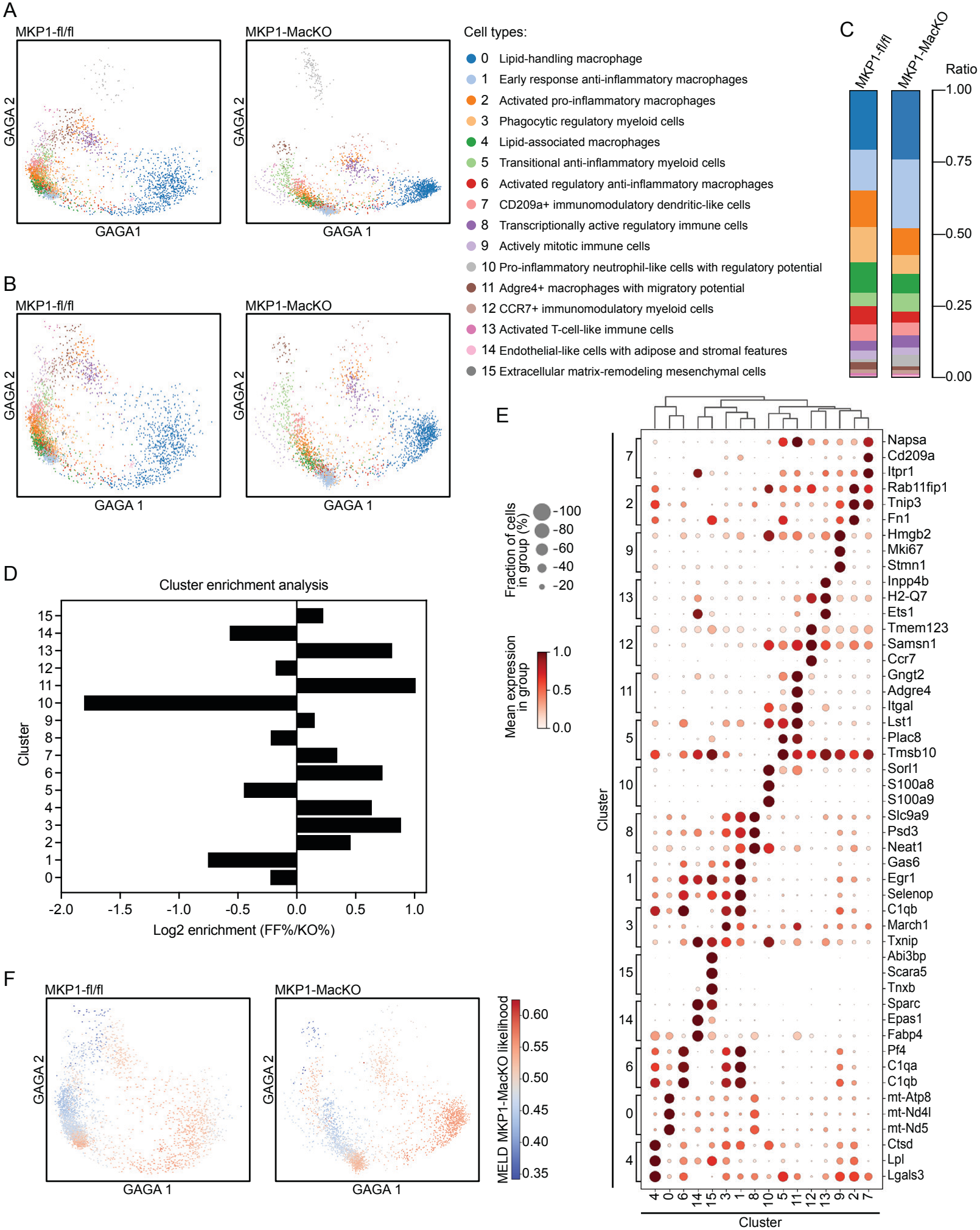
High-resolution manifold analysis resolves the ATM landscape in MKP1 macrophage-deficient mice. (**A**) 2D GAGA embedding of a 3D PHATE (potential of heat-diffusion for affinity-based transition embedding) manifold derived from live CD45^+^ CD11b^+^ cells sorted from the eWAT of HFD-fed *Mkp1^fl/fl^* and MKP1-MacKO mice. (**B**) Refined 2D GAGA embedding following the exclusion of neutrophil-like cells (Cluster 10). (**C**) Proportional distribution of major macrophage-centric populations identified via manifold-based clustering. (**D**) Cluster enrichment analysis displaying the relative expansion or contraction of specific niches (Log2 enrichment). (**E**) Bubble plot of the top three signature genes characterizing each of the 16 clusters. (**F**) MELD (Maximum Likelihood Estimate of Differential Abundance) analysis rendered on the 2D GAGA embedding, illustrating the continuous relative likelihood of condition-specific enrichment.

MKP1 deficiency effectively limited the expansion of the pro-inflammatory and pathological macrophage subsets (Figures 7B – E and Supplemental Figures 10 and 11). Cluster 2 decreased, representing activated pro-inflammatory macrophages, defined by genes driving adhesion and recruitment (*Fn1* (92, 93), *Ccr2* (89–91)) and NF-κB signaling (*Tnip3* (94), *Malt1* (95)), characteristic of monocyte-derived inflammatory cells. Cluster 3 functioned as a phagocytic regulatory population, expressing markers of efferocytosis and tissue surveillance (*C1qa/b* (57), *Maf* (82, 96)) alongside redox regulators (*Txnip* (97), *March1* (98)). This specialized signature for apoptotic cell clearance and oxidative stress responses were lower in HFD-fed MKP1-MacKO consistent with a reduced inflammatory burden within the eWAT. Finally, Cluster 4 corresponded to lipid-associated macrophages (LAMs), a hallmark of obese adipose tissue. This niche was defined by expression of lipid-sensing and processing genes (*Trem2* (46, 52), *Cd9* (46, 52), *Lpl* (51), *Fabp5* (99, 100)), which are typically associated with inflammatory remodeling and crown-like structure formation was lower in MKP1-MacKO. Collectively, the reprogramming of multiple macrophage sub-populations in MKP1-MacKO mice identifies macrophage MKP1 as a driver of the pathological ATM response under excess nutrient conditions.

The ATM’s occupying the eWAT environment encompassed several clusters involved in fine-tuning immune responses and maintaining stromal integrity (Figures 7B – E and Supplemental Figures 10 and 11). Clusters 6 and 7 represented regulatory and immunomodulatory niches; notably Cluster 6 (*C1qa/b* (57), *Mgl2* (101)) showed a reduction in MKP1-MacKO mice, while Cluster 8 (*Neat1*) (48), representing transcriptionally active regulatory cells, was expanded. Cluster 9 comprised actively mitotic immune cells (*Stmn1* (102), *Mki67* (103)), reflecting the local proliferative capacity of ATMs under chronic overnutrition, which remained comparable between genotypes. Interestingly, Cluster 11, characterized by a migratory gene signature (*Itgal* (104), *Adgre4* (105)), was markedly diminished in MKP1-MacKO eWAT, further suggesting that MKP1 deficiency may limit the recruitment and/or trafficking of pathological macrophage subsets. Clusters 12 and 13 represented *Ccr7⁺* immunomodulatory cells and T-cell-like immune populations, respectively, providing a link between innate and adaptive signaling within the adipose microenvironment. Finally, our analysis identified two non-hematopoietic clusters that highlight the high-resolution capture of the stroma: Cluster 14, enriched for endothelial-like markers (*Fabp4* (*49*)*, Epas1* (*106, 107*)) with adipose-specific features and Cluster 15 exhibiting an extracellular matrix-remodeling mesenchymal signature (*Tnxb* (*108*)*, Scara5* (*109*)*, Abi3bp* (110)). While Cluster 14 showed an expansion in MKP1-MacKO mice, the mesenchymal Cluster 15 remained stable, suggesting that the metabolic benefits of macrophage MKP1 ablation may involve crosstalk with the vascular endothelium. Collectively, these high-resolution manifold single cell ATM analyses demonstrate that macrophage MKP1 deficiency triggers a global remodeling of the eWAT immune and stromal landscape. This is accomplished by suppressing pathological recruitment (Clusters 2, 3, 4, 11) and promoting homeostatic, lipid-handling, and endothelial-supportive niches (Clusters 0, 1, 5, 14) (Figures 7B – E and Supplemental Figures 10 and 11).

To precisely identify the ATM subpopulations most responsive to MKP1 deletion, we employed MELD (Maximum Likelihood Estimate of Differential Abundance) analysis (65). This approach quantifies cell-state enrichment by calculating the relative likelihood of cells originating from either the *Mkp1^fl/fl^* or MKP1-MacKO conditions. While the differential abundance was calculated using the underlying graph structure, these likelihood scores were projected onto the 2D GAGA embeddings to provide a continuous, high-resolution map of condition-specific enrichment (Figure 7F and interactive data analysis in Supplementary Additional File 1.) Quantification of the MELD MKP1-MacKO likelihood across all 15 macrophage-centric clusters revealed a distinct hierarchy of response, pinpointing the specific niches most susceptible to MKP1-mediated remodeling (Figure 7F). Consistent with our cluster enrichment findings, non-hematopoietic endothelial-like cells (Cluster 14, likelihood = 0.565) and lipid-handling macrophages (Cluster 0, likelihood = 0.538) exhibited the highest likelihood of originating from the MKP1-MacKO eWAT. Furthermore, early response anti-inflammatory macrophages (Cluster 1, likelihood = 0.519) and transcriptionally active regulatory cells (Cluster 8, likelihood = 0.522) also showed significant enrichment in MKP1-MacKO mice. Conversely, pathological ATM subsets were characterized by markedly lower MKP1-MacKO likelihood scores, indicating their depletion in the absence of MKP1. This included *Adgre4^+^* migratory macrophages (Cluster 11, likelihood = 0.398), activated T-cell-like populations (Cluster 13, likelihood = 0.434), and lipid-associated macrophages (Cluster 4, likelihood = 0.466). Notably, the classical pro-inflammatory population (Cluster 2, likelihood = 0.462) also resided in the low likelihood regions of the MELD map. These results refine our understanding of the effects of macrophage MKP1 on the ATM landscape and suggests that macrophage MKP1 in the obesogenic niche of eWAT restrains the accumulation of metabolically active (Cluster 0) and pro-resolving (Cluster 1) niches while expanding niches associated with pathological recruitment and chronic inflammation (Clusters 11, 4, 2). Thus, macrophage MKP1 in obesity promotes a deleterious eWAT microenvironment consistent with the pathophysiological assignment of this fat depot in systemic metabolic dysfunction.

### MIOFlow trajectory analysis reveals MKP1-dependent kinetic reprogramming of ATM polarization

To further elucidate the dynamic transitions between ATM states, we performed trajectory analysis using MIOFlow (111) projected onto the PHATE manifold. This analysis produces continuous trajectories marking the progression of individual cells, revealing distinct trajectories toward either pathological or pro-resolving phenotypic poles (Figure 8A and interactive trajectory analysis in Supplementary Additional File 2). To characterize the gene expression kinetics along these paths, we analyzed cluster-specific signature genes as a function of continuous pseudotime (Figure 8B and Supplemental Figure 12). In these profiles, the solid lines represent mean expression levels, horizontal shaded areas indicate peak expression windows, and vertical shaded regions denote cell-to-cell transcriptional variation in gene expression. Based upon the integration of cluster enrichment and MELD likelihood scores (Figure 7B – D and F), we prioritized the analysis of Clusters 0 through 5, which constitute the primary functional axis of the ATM response to MKP1 deficiency (Figure 8B). In the expanded clusters of MKP1-MacKO mice (Clusters 0, 1, 5), signature genes exhibited an accelerated and/or sustained kinetic profile (Figure 8B). Cluster 0 (lipid-handling) emerged at the earliest stages of the trajectory (Figure 8A). In the absence of MKP1, cells in Cluster 0 exhibited an early peak in the mean expression of mitochondrial genes (*mt-Nd5* (*66*)*, mt-Atp8* (68)) with a shorter continuous pseudotime expression window, consistent with their early transcriptional response associated with enhanced capacity for lipid degradation. Similarly, Cluster 1 (early response anti-inflammatory) showed robust and accelerated activation of pro-resolving genes (*Egr1* (71, 72)*, Gas6* (73–76)*, Zfp36* (77, 78)), suggesting a rapid commitment to an anti-inflammatory state. Cluster 5 (transitional) also displayed an earlier onset of its signature genes (*Tmsb10* (88)*, Plac8* (*112*)*, Thbs1* (84–86)), accompanied by lower mean expression levels but a more prolonged expression window, suggesting an earlier and more sustained transcriptional transition between inflammatory activation and tissue remodeling in the absence of MKP1. Conversely, MKP1 deficiency effectively curtailed the kinetics of pathological ATM subsets. In Cluster 2 (activated pro-inflammatory), the recruitment and NF-κB signaling genes (*Fn1* (92, 93)*, Ccr2* (89–91)*, Tnip3* (94)) peaked and declined earlier in the absence of MKP1 suggesting that the pro-inflammatory signal is curtailed in duration rather than in amplitude. Cluster 3 (phagocytic regulatory) exhibited a unique kinetic shift where signature genes (*Txnip* (97)*, C1qa/b* (57)) were activated earlier but for a drastically shortened duration, suggesting that MKP1-MacKO macrophages participate in efferocytosis earlier but exit this state more rapidly possibly due to lower apoptotic-inducing signals. Notably, signature genes for Cluster 4 LAMs, such as *Trem2* (46, 52) and *Lpl* (51), rose earlier and over a narrower window in MKP1-MacKO macrophages, with peak levels comparable between genotypes. Collectively, our data demonstrate that MKP1 deficiency reprograms the ATM landscape, shifting the functional window of lipid-handling, early anti-inflammatory and transitional clusters (Clusters 0, 1, 5) earlier, while shortening the persistence of pro-inflammatory and pathological niches (Clusters 2, 3, 4). Thus, under conditions of excess nutrition which results in MKP1 overexpression in ATMs the initiation and duration of the transcriptional trajectory that dictate the macrophage state deviates toward chronic inflammatory signatures and impaired lipid processing and homeostatic resolution.

**Figure 8.**
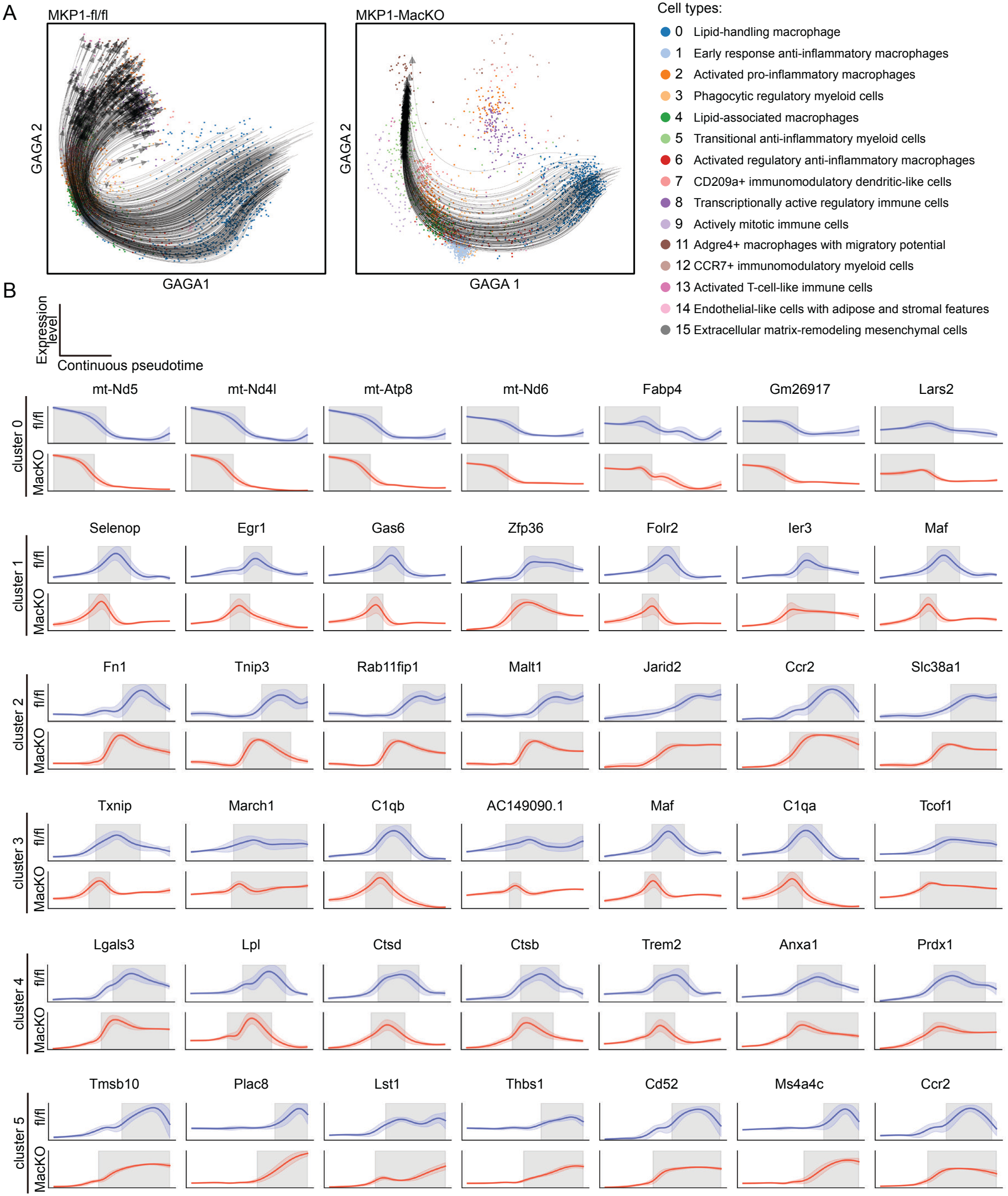
MKP1 reprograms the kinetics of ATM sub-population transcriptional trajectories. **(A)** MIO Flow-based trajectory inference projected onto the PHATE manifold, illustrating the developmental vectors of individual ATMs of HFD-fed *Mkp1^fl/fl^* and MKP1-MacKO mice. (**B**) Gene expression kinetics of cluster-specific signature genes as a function of continuous pseudotime. The solid lines represent mean expression levels; horizontal shaded areas indicate peak expression windows; and vertical shaded regions denote cell-to-cell transcriptional variation (heterogeneity) within each cluster.

## Discussion

The expansion of AT during obesity triggers a cascade of immunometabolic stressors that mediates an adaptive response (1, 113). The initiation of the adaptive AT response is accompanied by the infiltration of immune cells which drives chronic inflammation that fuels insulin resistance and type 2 diabetes. Here, we identify *DUSP1* (MKP1) as a major stress-responsive MKP that is upregulated in both AT and within ATM populations of obese humans. Macrophage MKP1 is localized to the nucleus and serves as an integrator of stress-responsive signals delivered by, p38 MAPK and JNK, to control transcriptional responses. While previous studies reported a role for JNK in macrophages in metabolic regulation the spatial contexts of JNK signaling are not recapitulated in this model (12), nor those in similar macrophage p38 MAPK-deficient models (11, 13–15). Since MKP1 locally dephosphorylates both JNK and p38 MAPK in the nucleus its role in macrophages resists inference from these MAPK models. By utilizing MKP1-MacKO mice, we demonstrate that macrophage MKP1 deficiency is sufficient to confer resistance to obesity-induced weight gain and systemic glucose intolerance. Further, our study reveals a role for MKP1 for the emergence of deleterious macrophage sub-populations in obesity within visceral fat depots that promotes a chronic pro-inflammatory state. These data define macrophage MKP1 as a critical mediator of pathologic immunometabolic dysfunction.

Inspection of publicly available bulk and scRNA-seq databases from obese patients revealed that in both fat and macrophage sub-populations that MKP1 is the most upregulated metabolically-associated MKP. Although others have reported the upregulation of MKP1 in fat tissue and peripheral blood mononuclear cells of obese patients (27), demonstration that it is amongst the most upregulated of the MKP family members in obese humans imply that it likely plays an important role in handling stress-responses in both fat and macrophages in obesity.

Immunometabolic stressors such as oxidative stress, hypoxia, pro-inflammatory cytokines and free fatty acids induce MKP1 expression. Other MKPs, were also induced and to varying extents may contribute to the development of dysfunctional metabolic outputs. Notably, *DUSP2* (PAC1), which is largely restricted to expression in hematopoietic cells, was the nearest to MKP1 in its levels of upregulation in various macrophage sub-populations. However, studies on *DUSP2* do not implicate it in the progression of obesity or insulin resistance (35).

MKP1-MacKO mice were found to be resistant to diet-induced obesity and this was attributed to reduced fat mass. While MKP1-MacKO mice exhibited reduced adiposity across both visceral and subcutaneous depots, the molecular and immunological signatures between these depots were profoundly different. In eWAT, metabolic protection was tightly coupled with attenuated pro-inflammatory cytokine expression (*Il6, Tnfa, Tgfb*) and reduced crown-like structure (CLS) formation. In contrast, the reduction in the weight of sWAT occurred largely in the absence of canonical pro-inflammatory remodeling. This divergence aligns with the consensus on adipose depot heterogeneity (3–5). Visceral depots such as eWAT are highly susceptible to pathological expansion, characterized by adipocyte death and the aggressive recruitment of bone marrow-derived macrophages that drive metainflammation (3–5). Our data suggest that macrophage MKP1 is a requisite factor for this inflammatory commitment in visceral fat and is a likely reason for the development of glucose intolerance under obesogenic conditions. Conversely, sWAT is recognized for its greater expandability and inherently more favorable immune microenvironment. Intriguingly, while HFD challenge triggered a multi-cytokine inflammatory response in the eWAT of control mice, the sWAT response was notably muted, with *Il10* being the cytokine significantly induced. This elevation of *Il10* in sWAT may represent a compensatory homeostatic mechanism aimed at buffering systemic metabolic stress and preserving local tissue integrity (114). This immunological resilience status of sWAT appears to be sustained until the late stages of obesity, whereas eWAT rapidly succumbs to the inflammatory pressures of the obesogenic state.

sWAT mass was reduced in MKP1-MacKO mice despite minimal local immune changes suggests that its remodeling is likely driven by systemic crosstalk and/or remote neuro-endocrine cues (115, 116). For instance, the metabolic improvements initiated by ameliorating the eWAT inflammatory landscape may enhance systemic glucose intolerance or alter sympathetic nervous system outflow to sWAT, promoting lipid mobilization through inter-organ signaling. In this regard, it is important to acknowledge that *LysM-*Cre deletion of MKP1 in macrophages would have also deleted it from monocytes and neutrophils. Additionally, secondary effects of resident macrophages in the liver and brain (microglia) cannot be excluded. However, the lack of an effect on whole-body energy expenditure, feeding and locomotion in MKP1-MacKO mice fed a HFD argue for a peripheral immunometabolic response rather than a central effect mediated through microglia. We also demonstrate that loss of macrophage MKP1 limits ATM homing and/or retention as suggested by the *in vivo* AT imaging results. The mechanism of how MKP1 is not only upregulated in ATMs but also the underlying mechanism relating to its ability to affect macrophage homing and/or retention remain to be resolved. Nonetheless, these findings position macrophage MKP1 as an associated driver of visceral metainflammation and highlight the importance of targeting the visceral-immune axis to achieve systemic metabolic benefits.

High-resolution scRNA-seq and manifold analysis identified that MKP1 deficiency does not merely skew macrophage populations, but in addition it kinetically reprograms their developmental trajectories. Indeed, to the best of our knowledge this is the first demonstration of a MKP, and thus a MAPK-dependent assignment of ATM populations within the eWAT niche in response to HFD. We suggest that MKP1 acts as a molecular rheostat to maintain homeostatic and metabolic sensing programs within ATMs. By suppressing the nuclear pool of p38 MAPK and/or JNK, MKP1 regulates MAPK-mediated transcription of immediate early genes (such as *Egr1* (71, 72)) and anti-inflammatory mediators such as *Gas6* (73–76) and *Zfp36* (77, 78). Notably, macrophage MKP1 deficiency attenuated the LAM signature (*Trem2*, *Cd9* (46, 52)) in our scRNA-seq clusters. A role for both CD9 and Trem2 as positive and negative effectors of macrophage lipid handling, AT infiltration, adhesion and local AT fibrosis have been proposed (52, 117, 118). Additionally, LAMs assemble to constitute CLSs which are hallmarks of chronic inflammation that are involved in maintaining AT homeostasis by undergoing efferocytosis. Whether MKP1 in LAMs mediates the development of CLS, efferocytosis and/or other adipocyte remodeling processes remains to be investigated. We propose that in obesity, macrophage MKP1 overexpression skews the macrophage landscape towards impaired lipid clearance and possibly increased lipotoxicity consistent with a maladaptive pro-inflammatory state.

In summary, our study identifies MKP1 as a pivotal regulator of the ATM landscape. By driving the transition from homeostatic lipid-handling to pathological inflammation, MKP1 serves as a key bridge between nutrient excess and metabolic failure. Future therapeutic strategies aimed at selectively inhibiting macrophage MKP1 may offer a unique approach to uncoupling obesity from its most devastating metabolic consequences, such as type 2 diabetes and cardiovascular disease.

## Methods

### Sex as a biological variable

MKP1 mouse models may exhibit dimorphic phenotypes (119). However, because female mice are known to be resistant to AT inflammation during diet-induced obesity (120) all studies were performed in male mice.

### Analysis of publicly available human biopsy datasets

The transcriptional profile of *DUSP1* in human adipose tissue used publicly available bulk RNA-sequencing datasets. Bulk RNA-seq data from healthy and obese cohorts, including GSE64567, GSE88837, and PMID: 28123940, were accessed and visualized via the Adipose Tissue Knowledge Portal (30).

### Human Adipose Tissue Macrophage scRNA-seq Dataset Processing

scRNA-seq data were obtained from the publicly available Gene Expression Omnibus (GEO) dataset GSE156110, which includes adipose tissue macrophage populations isolated from lean and obese human subjects. Raw count matrices corresponding to lean (GSM4724867) and obese (GSM4724868) samples were downloaded from GEO and processed in R (version 4.3.0) using the Seurat package (Version 5.0). Raw gene expression matrices were imported into R and converted into sparse matrix format for downstream analyses. Ensembl gene identifiers were mapped to HGNC gene symbols using the biomaRt package with the Ensembl human annotation database (hsapiens_gene_ensembl). Genes lacking valid HGNC annotations or containing duplicated mappings were excluded. Duplicate gene symbols were removed to retain unique annotated genes for downstream analyses. Separate Seurat objects were generated for lean and obese samples and subsequently merged into a combined dataset. Standard Seurat preprocessing workflows were applied, including log-normalization of gene expression values, identification of highly variable genes, data scaling, and principal component analysis (PCA). A shared nearest-neighbor graph was constructed using the top 20 principal components, followed by unsupervised clustering at a resolution of 0.5.

### Quality Control and Cell Population Filtering

Following initial unsupervised clustering, macrophage-enriched populations were identified based on expression of canonical myeloid and macrophage markers used during fluorescence-activated cell sorting (FACS), including CD45 (PTPRC), CD14, and CD11B (ITGAM). Clusters lacking expression of these canonical markers (clusters 4, 5, 11, and 13) were considered low-confidence or non-myeloid populations and excluded from downstream analyses.

### UMAP Dimensionality Reduction and Cell-Type Annotation

Uniform Manifold Approximation and Projection (UMAP) dimensionality reduction was performed using the top 20 principal components with the RunUMAP function in Seurat. UMAP embeddings were used to visualize transcriptionally distinct macrophage and myeloid cell populations across lean and obese conditions. Cell clusters were manually annotated based on expression patterns of established lineage and activation-state marker genes visualized using DotPlot, FeaturePlot, and VlnPlot functions in Seurat. Marker genes used for annotation included THBS1, FCGR3A, HES4, FCGR2B, FCER1A, S100A8, FCAR, TREM2, CD9, LYVE1, SELENOP, CCL3, TNF, and CXCL3. Annotated cell populations included inflammatory macrophages (IM), perivascular macrophages (PVM), monocytes (Mo-1 and Mo-2), lipid-associated macrophages (LAM), non-classical monocytes (ncMo), and neutrophils (Neu).

### Differential Gene Expression Analysis

Differential gene expression (DGE) analyses comparing lean and obese conditions were performed independently within each annotated cell population using the FindMarkers function in Seurat. Genes were retained for analysis if they were expressed in at least 10% of cells within a given population (min.pct = 0.10) and exhibited an absolute log2 fold-change greater than 0.25. Statistical significance was assessed using the Wilcoxon rank-sum test, and p-values were adjusted for multiple testing using the Bonferroni correction implemented in Seurat. Differential expression results from all annotated cell populations were combined into a unified summary table for downstream analyses and visualization. Emphasis was placed on dual-specificity phosphatase (DUSP) family genes to investigate obesity-associated stress-response signaling across macrophage subtypes.

### *DUSP1* Expression Analysis and Differential DUSP Gene Analysis

To evaluate stress-response signaling across macrophage populations, *DUSP1* expression was examined in selected annotated cell types. Expression values were extracted using the FetchData function. Violin plots with overlaid boxplots were generated using ggplot2 and ggpubr to compare *DUSP1* expression between lean and obese conditions within each cell population. Statistical comparisons between conditions were performed using two-sided Wilcoxon rank-sum tests implemented through the stat_compare_means function in ggpubr. Volcano plots were generated to visualize differential expression patterns across macrophage populations by plotting average log2 fold-change against the negative log10 adjusted p-value. *DUSP* family genes were specifically highlighted to identify obesity-associated transcriptional alterations within distinct macrophage subtypes. Graphical visualizations and volcano plots were generated using GraphPad Prism (Version 10). Differentially expressed *DUSP* family genes were additionally summarized in tabular format based on adjusted p-value and fold-change thresholds for downstream interpretation and figure generation.

### Mouse models and macrophage isolation

The Yale University School of Medicine Institutional Animal Care and Use Committee approved all animal studies. Generation of *Mkp1^flox/flox^* (*Mkp1^fl/fl^*) have been described previously (26). Macrophage-specific MKP1 knockout mice (MKP1-MacKO) were generated by crossing *Mkp1^fl/fl^* mice with LysM2-Cre transgenic mice. Male *Mkp1^fl/fl^* and MKP1-MacKO mice at 8 weeks old were fed with chow (#2018S, Envigo), high fat diet (HFD) (#D12492, Research Diets) for 12 weeks. Mice were housed within a temperature of approximately 74 °F (humidity ∼44%) with 12/12 hours dark/light cycle and given free access to food and water. Primary bone marrow-derived macrophages (BMDMs) were cultured as previously described (20). Bone marrow cells were plated in RPMI (#11875-093, Gibco) supplemented with 10% heat-inactivated FBS (#F0926-500ML, Sigma-Aldrich), 1% antibiotics (#15140-122, Gibco), 1% sodium pyruvate (#11360-070, Gibco), 0.5% β-mercaptoethanol (#21985-023, Gibco) and 20% L929 cell-conditioned medium in petri dishes for 3 days. Non-adherent cells were collected, centrifuged, and the resulting cell pellet was resuspended and replated into tissue culture dishes for an additional 4 days. After washing, BMDMs were harvested for RNA or protein extraction for downstream analyses.

### Body composition analysis

Body composition was measured using EchoMRI (Bruker mini-spec Analyzer; Echo Medical Systems, Houston, TX) in conscious male *Mkp1^fl/fl^* and MKP1-MacKO mice fed chow until 20 weeks of age or subjected to 12 weeks of HFD starting at 8 weeks, to assess whole-body fat and lean mass (19).

### Glucose tolerance test (GTT) and insulin tolerance test (ITT)

For GTT, mice were fasted for 16 hours, and glucose solution (Sigma Aldrich) was delivered by i.p. injection based on body weight (1 g/kg). For ITT, mice were fasted for 4 hours, and insulin was given by i.p. injection (1 U/kg). For both GTT and ITT, the level of blood glucose was measured by handheld glucometer (OneTouch Ultra, LifeScan Inc.) at baseline and 15, 30, 60, 90 and 120 minute time points (26).

### Metabolic calorimetry

Metabolic parameters were acquired from male *Mkp1^fl/fl^* and MKP1-MacKO mice fed a HFD for 6 weeks, starting at 8 weeks of age. Mice were single housed for one week prior to and throughout the metabolic cage studies, which were conducted as previously described (26). All mice were maintained on a 12-hour light-dark cycle. Metabolic parameters, including body weight, food consumption, oxygen consumption (VO_2_), carbon dioxide production (VCO_2_), mean respiratory exchange ratio, mean energy expenditure, pedestrian locomotion, locomotor activity, distance in cage locomotion, and wheel counts were continuously monitored for 7 days using the Promethion Core System (Sable Systems International). Data are presented as the average over the 7-day monitoring period.

### Histological and immunohistochemical analyses

Mice were euthanized by CO₂ inhalation and transcardially perfused with ice-cold PBS (pH 7.4). White adipose tissues (WAT) were collected and fixed in 4% paraformaldehyde (PFA) overnight, then paraffin-embedded and sectioned at 4 μm thickness. Following deparaffinization and rehydration, sections were processed for different staining protocols. For histological analysis, hematoxylin and eosin (H&E) staining was performed as previously described (19, 26). For immunohistochemistry (IHC) sections were incubated with specific primary and secondary antibodies, followed by hematoxylin counterstaining for nuclei. Bright-field images (H&E and IHC) were captured using an Olympus BX51 microscope. Adipocyte size was quantified based on three randomly selected fields per mouse.

### RNA extraction and real-time PCR

Total RNA was extracted using the RNeasy Kit (#74104, Qiagen) according to the manufacturer’s instructions (19). One microgram of RNA was reverse-transcribed into cDNA using the High-Capacity cDNA Reverse Transcription Kit (#4368814, Applied Biosystems, Thermo Fisher Scientific). Quantitative real-time PCR was performed with TaqMan Gene Expression Master Mix (#4369016, Applied Biosystems) or PowerUp SYBR Green Master Mix (#A25742, Applied Biosystems) on a QuantStudio 3 system (Applied Biosystems). 18S rRNA served as the housekeeping gene, and gene expression levels were calculated as fold change relative to control. The primers are listed in Supplemental Tables 2 and 3.

### Protein isolation and immunoblotting

WAT (100 mg) were homogenized with RIPA buffer (25 mM Tris-pH7.4, 150 mM NaCl, 5 mM EDTA, 1% NP-40, 0.5% Sodium deoxycholate, 0.1% SDS) containing protease inhibitors (1 mM benzamidine, 1 μg/ml pepstatin A, 5 μg/ml leupeptin, 5 μg/ml aprotinin, 1 mM PMSF) and phosphatase inhibitors (5 mM sodium fluoride (NaF), 1 mM sodium orthovanadate (Na_3_VO_4_)). Lysates were collected by centrifugation, and protein concentrations were determined by BCA assay. Fourty microgram samples were mixed with SDS sample buffer, separated by SDS-PAGE and subjected to immunoblotting as previously described (19). For immunoblotting, membranes were incubated overnight at 4°C with primary antibody, followed by 1 hour incubation at room temperature with secondary antibody. The signal was detected with significance defined as a two-sided adjusted p-value < 0.05. SuperSignal™ West Dura Extended Duration Substrate (#34075, Thermo Fisher Scientific) and quantified by ImageJ software. The target proteins were normalized to HSP90 or the corresponding total MAPK as a loading control. Antibodies used in this study are listed in Supplemental Table 1.

### Adipose tissue stromal vascular fraction collection

Stromal vascular fractions (SVFs) were isolated as previously described (121). AT from both sides were pooled in RPMI supplemented with 10% FBS and antibiotics, minced using sterilized razor blades, and digested in Collagenase II (#LS004176, Worthington-Biochem) digestion buffer, 10 ml for chow-fed and 20 ml for HFD-fed animals. Digestion was carried out in a 37°C water bath with 200 rpm shaking and vortexing every 10 min, lasting 30-40 min for visceral fat and 60-70 min for subcutaneous fat until complete dissociation. After centrifugation, the pellet was resuspended in RPMI, filtered through a 100 µm strainer, and washed with additional RPMI. Red blood cells were lysed using RBC lysis buffer (#420301, BioLegend), quenched with RPMI, and passed through a 70 µm strainer. A final centrifugation was performed, and the SVF pellet was used for downstream analysis.

### Flow cytometry and cell sorting

For flow cytometry analysis (121), SVF were fixed with 4% PFA. After washing, cells were blocked with anti-mouse CD16/CD32 Fc Block (1:100, #553142, BD Biosciences), followed by staining with the surface markers. Samples were acquired using a BD FACSymphony flow cytometer with Diva software (v8.0.1), and data were analyzed using FlowJo software (v10.3). For cell sorting used in single-cell RNA sequencing (scRNA-seq), live SVF cells were blocked with anti-mouse CD16/CD32 Fc Block, then stained with surface markers including anti-CD45-BUV395 and anti-CD11b-BB700 antibodies. After washing, live CD45^+^ CD11b^+^ cells were identified by exclusion of NIR dye-positive cells using the eFluor 780 fixable viability dye (#65-0865-14, Invitrogen). Cell sorting was performed on a BD FACSAria flow cytometer with Diva software (v8.0.1), and data were analyzed with FlowJo software (v10.3). Antibodies used in this study are listed in Supplemental Table 4.

### Tissue clearing, immunolabeling and imaging

Tissue clearing and immunolabeling were performed using the AdipoClear (iDISCO) protocol, as previously described (42, 43). Tissue samples were collected from mice following deep anesthesia with isoflurane and intracardiac perfusion with ice-cold PBS and 4% PFA at 4 °C. Harvested tissues were post-fixed in 4% PFA for 24 hours at 4 °C, then washed in PBS. Samples were dehydrated at 4 °C through a graded methanol/B1N series (20% to 100% methanol in B1N buffer: 0.1% Triton X-100, 200 mM glycine, 10 mM NaOH, 0.02% sodium azide). Delipidation was performed in dichloromethane (DCM), followed by overnight incubation and an additional 5-hour DCM wash the next day. After delipidation, samples were rehydrated through a reverse methanol/B1N gradient (100% to 20%), then washed in B1N buffer and PTxwH buffer (0.1% Triton X-100, 0.05% Tween-20, 2 µg/mL heparin in PBS). After blocking, immunolabeling was carried out at room temperature with primary antibodies diluted in PTxwH for 5 days under gentle rotation. Samples were then washed sequentially in PTxwH (from 5 min to overnight), followed by incubation with secondary antibodies for 5 days and another series of washes. Following staining, samples were embedded in 0.75% agarose in PBS, trimmed into blocks, and dehydrated through a methanol gradient (25% to 100%). Cleared samples were washed in DCM, then incubated overnight in dibenzyl ether (DBE; Sigma-Aldrich). Final samples were stored in DBE at room temperature in the dark until imaging. The iDISCO cleared, agarose-embedded samples were imaged using a light-sheet microscope (Ultramicroscope Blaze, Miltenyi Biotec) equipped with a scientific CMOS (sCMOS) camera and an MI PLAN 4× objective lens (zoom 0.60). Samples were mounted on the sample arm and fully immersed in ethyl cinnamate (refractive index = 1.55) to minimize optical aberrations. Image acquisition was performed using ImSpector Pro software (v7.7.2) (Miltenyi Biotec) in ultramicroscope expert instrument mode. Multicolor mosaic imaging was conducted using three laser lines: 640 nm (100% power, 15 ms exposure) for CD63, 568 nm (98% power, 18 ms exposure), and 488 nm (90% power, 18 ms exposure) to capture autofluorescence. The light sheet was generated by illuminating the laser from both the sides with a sheet width of 50% and a thickness of 5.00 µm. Z-stacks were acquired with a step size of 2.5 µm. Following acquisition, individual tiles were stitched using Imaris Stitcher software (Oxford Instruments). Subsequent 3D projection, visualization and quantification were performed using Imaris software (Oxford Instruments). Antibodies used in this study are listed in Supplemental Table 1.

### Single-cell RNA sequencing and data processing

SVF was isolated from eWAT of 12-week HFD-fed male *Mkp1^fl/fl^* and MKP1-MacKO mice (3 mice per genotype). Samples within each genotype were pooled, and live CD45^+^ CD11b^+^ macrophages were isolated via flow cytometry sorting as described above. Approximately 10,000 sorted cells per group were processed using the Chromium Next GEM Single Cell 3’ Reagent Kit v3.1 (10x Genomics). Libraries were sequenced on an Illumina NovaSeq 6000 platform using a paired-end configuration. Raw sequencing reads were aligned to the mouse reference genome (mm10), and transcript quantification was performed using the Cell Ranger pipeline (v7.0.0; 10x Genomics).

### Data filtering and quality control

Standard quality-control thresholds were applied: cells with fewer than 200 detected genes and genes detected in fewer than 3 cells were removed; counts were library-size normalized to 104 per cell and log(1 + x)-transformed; highly variable genes (mean expression in [0.0125, 3]; minimum normalized dispersion 0.5) were retained, standardized to unit variance, and clipped at a maximum of 10. A 50-component principal-component analysis (PCA) was computed and a 10-nearest-neighbour graph on the top 40 PCs was constructed. Six cells clearly separated from the main manifold in an initial PHATE (122) embedding (PHATE1 > 0.08) were removed, yielding a working set of 6,729 cells and 3,425 genes that was used for all subsequent analysis.

### Dimensionality reduction and visualization

A three-dimensional PHATE embedding (122) was computed on the scaled highly-variable-gene matrix and used for visualization of cluster structure and genotype distribution. For publication-grade figures, an alternative two-dimensional embedding was produced with a two-stage geometry-aware autoencoder (GAGA) (123) that projects the 50-D PCA representation into a 2-D latent space. GAGA uses a multilayer-perceptron encoder and decoder with hidden sizes [128, 64] and is trained in two phases: in Phase 1 (100 epochs, encoder only; Adam, learning rate 10−3), the loss is a distance-preservation term between pairwise Euclidean distances in the latent space and pairwise Euclidean distances in a standardized PHATE embedding; in Phase 2 (100 epochs, decoder only), the loss is PCA reconstruction error. The resulting embedding preserves the global topology recovered by PHATE while remaining smooth and differentiable, allowing a continuous-time trajectory model (see Trajectory inference and continuous pseudotime below) to be integrated through it. For presentation, the embedding was rotated by −π/4 (FF) or −π/3 followed by a horizontal flip (MKP1-MacKO) so that matched biological structures appeared in a common visual orientation across panels.

### Clustering and marker-gene identification

Unsupervised Leiden clustering (124) was run on the shared-nearest-neighbor graph at resolution 0.5, yielding 16 clusters on the combined object. These reference cluster labels were transferred onto the per-condition AnnData objects by matching cell barcodes. Per-cluster differentially expressed genes were identified with scanpy.tl.rank genes groups (111) using the Wilcoxon rank-sum test. The ten top-ranked genes for each cluster were tabulated, deduplicated across clusters, and visualized in variance-scaled dot plots to verify specificity. A biological annotation was manually assigned to each cluster based on its marker-gene program and used consistently in all downstream figures.

### Differential-abundance analysis with MELD

Condition-level enrichment was quantified at single-cell resolution using MELD (125). Sample densities for *Mkp1^fl/fl^* and MKP1-MacKO were estimated on the kNN graph of the combined object and normalized to a per-cell likelihood of each genotype. Cluster-level statistics – the mean, median, and standard deviation of the MKP1-MacKO likelihood and the *Mkp1^fl/fl^* / MKP1-MacKO cell counts and fractions – were then computed by aggregating these per-cell likelihoods over the transferred reference cluster labels. Clusters were ranked by mean MKP1-MacKO likelihood, and the resulting enrichment table was joined to the cluster annotations to guide biological interpretation. MELD likelihoods were also rendered directly on the 2-D embedding as continuous colorings in both combined and split-genotype views.

### Outlier cluster identification and removal

Two independent outlier-removal steps were applied. First, a biological outlier was identified by manual inspection of marker-gene programs: reference cluster 10 was characterized by canonical neutrophil markers (*S100a9*, *S100a8*, *Csf3r*, *Hdc*, *Il1r2*, *Mxd1*, *Gsr*) rather than the macrophage signature expressed by the remaining clusters. Because this population is biologically distinct from the macrophage compartment under study and would otherwise distort differential-expression and differential-abundance estimates and act as an uninformative attractor in trajectory construction, cluster 10 was excluded from all downstream figures. Where it was retained for completeness, it was colored neutral grey to be visually de-emphasized. Second, a small geometrically disconnected partition of the GAGA embedding was identified by an independent low-resolution Leiden pass (resolution = 0.2, stored as Leiden outlier), corresponding to one cluster per condition (*Mkp1^fl/fl^*: cluster 5; MKP1-MacKO: cluster 4), and was removed from the trajectory and gene-trend analyses. This second filter is geometric and is independent of the biological exclusion of reference cluster 10.

### Trajectory inference and continuous pseudotime

Trajectory inference was performed separately for each genotype on the 2-D GAGA embedding in three stages: coarse continuous pseudotime binning, continuous trajectory fitting with a neural ordinary differential equation, and decoding back into gene space. For continuous pseudotime binning rather than assigning diffusion continuous pseudotime, cells were partitioned with k-means on the PHATE coordinates (k = 10 for *Mkp1^fl/fl^*; k = 8 for MKP1-MacKO, after removing the Leiden outlier partition), and a manually curated cluster-to-bin map assigned each k-means cluster to an integer continuous pseudotime bin encoding the temporal ordering inferred from cluster position along the manifold. Because the MKP1-MacKO embedding visibly bifurcated into two divergent fates, two continuous pseudotime schemes were built for that condition: an “upper” branch over clusters [4, 1 and 3] with three bins, and a “lower” branch over clusters [4, 1, 6, 0, 7, 2 and 5] with six bins and per-cluster down-sampling to 200 cells. *Mkp1^fl/fl^* was modeled as a single trajectory.

### Continuous trajectory fitting

Continuous trajectories through the binned embedding were produced with MIOFlow (126), which learns a neural ordinary differential equation on the 2-D GAGA latent by matching the distribution of cells at each time bin. An MLP velocity field (hidden size 32) was integrated with torchdiffeq (127) and trained for 200 epochs with a cosine learning-rate schedule. The training objective was a weighted sum of an optimal-transport cost between predicted and empirical bin distributions, a density-matching term, and an energy regulariser on the learned velocity field (weights OT/density/energy: 1.0/0.0/0.05 for *Mkp1^fl/fl^*; 1.0/0.01/0.05 for the upper MKP1-MacKO branch; 1.0/0.01/0.01 for the lower MKP1-MacKO branch). At inference, 500 cells sampled from the first bin were used as initial conditions and integrated forward through 100 linearly spaced time points spanning the trajectory, producing a tensor of shape [100 × 500 × 2] per condition and branch.

### Decoding into gene space

Each 2-D trajectory sample was pushed back through the trained GAGA decoder, inverse-transformed through the PCA scaler, and projected to the full gene space via the stored principal components, Xgene = XPCV ⊤ + x̄, where V is the PC loading matrix and x̄ is the per-gene training mean. The encoder–decoder round trip was verified on the highly-variable genes by coefficient-of-determination and Pearson correlation on a representative gene panel.

### Gene-expression dynamics along continuous pseudotime analyses

For each cluster, the mean and ±1 s.d. envelope of the gene-space trajectory tensor were computed across the 500 trajectory samples at each of the 100 continuous pseudotime steps and plotted for the cluster’s ten top-ranked marker genes. A cluster-specific “activity window” – the range of continuous pseudotime indices over which the mean marker trajectory was non-zero – was shaded over each trend to make explicit where along the trajectory the cluster’s transcriptional program was active. Clusters were ordered along each trajectory by the position of their activity windows.

### Software and Statistical analysis

All computational analyses were performed in R using Seurat, biomaRt, ggplot2, and ggpubr packages unless otherwise specified. Statistical All the data are presented as the mean ± standard error of the mean (SEM) and statistical analyses performed using GraphPad Prism 10 Version 10.6.1 (GraphPad Software). All data were first subjected to a normality test. For parametric data, the differences between two groups were compared by unpaired student’s t-test, or among multiple groups were analyzed by one-way or two-way analysis of variance (ANOVA) combined with Tukey’s post-hoc test. For nonparametric data, the differences between two groups were compared by Mann-Whitney test, or among multiple groups were analyzed by Kruskal-Walli’s test. The *p* ≤ 0.05 was considered statistically significant. The study was not blinded.

### Data availability

All scRNA-seq datasets analyzed in this study are publicly available through the Gene Expression Omnibus (GEO) under accession number GSE156110.

### Code Availability

The code and analyses used in this study are provided in a public GitHub and Zenodo repositories [https://github.com/bennettlabyale/DUSP1-AT-scRNAseq, and https://github.com/bennettlabyale/MKP1-MacKO-ATM-scRNAseq].

## Acknowledgements

We thank Bernardo Stutz for support in the use of metabolic calorimetry experiments. Data generated using the metabolic cages was supported through a NIH equipment grant (1S10OD028588) and the Yale Center for Molecular and Systems Metabolism. This work was supported in part by NIH grant AR080152 to A.M.B. We thank Yale Flow Cytometry for their assistance with analysis and sorting service. The Core is supported in part by an NCI Cancer Center Support Grant # NIH P30 CA016359. The BD Symphony was supported by shared instrument grant # NIH S10 OD026996. This project was funded by NIH Grant DK34989: Silvio O. Conte Digestive Diseases Research Core Centers – 5P30DK034989. We thank the Yale Center for Cellular & Molecular Imaging for usage of their Zeiss LSM 880 Airyscan confocal microscope. This research also made use of the Yale West Campus Imaging Core (RRID:SCR_023380). We thank the Keck Microarray Shared Resource (KMSR) at Yale University for providing single-cell RNA sequencing services, including library preparation using the 10x Genomics Chromium platform. We also thank the Yale Center for Genome Analysis (YCGA) for sequencing support. Research reported in this publication was supported by the National Institute of General Medical Sciences of the National Institutes of Health under Award Number 1S10OD030363-01A1.

## Author Contributions

B.Q. performed experiments and analyzed and interpreted the data. L.Z. generated the MKP1 macrophage-specific knock-out mice. B.M. provided technical support for the tissue-clearing experiments and microscope analyses under the supervision of K.L. J.K. and S.V. analyzed the scRNA-seq data under the supervision of S.K. Z.S. analyzed scRNA-seq data to generate *DUSP* expression data in lean and obese subjects. D.A. supervised the human transcriptomic analyses and contributed to the interpretation of the findings. Preparation of the manuscript was performed by B.Q. and A.M.B. The project was conceived and supervised by A.M.B.

