## Supplemental Data (Figures 1-12) for "DUSP1 reprograms macrophages to drive adipose inflammation in obesity"


### LIST OF SUPPLEMENTAL FIGURES 1- 12


**Supplemental Figure 1.** *DUSP1* is the predominantly *DUSP* upregulated in macrophages from obese human white adipose tissue.

**Supplemental Figure 2.** Characterization of macrophage-specific MKP1 knockout mice.

**Supplemental Figure 3.** Characterization of $Mkp1^{fl/fl}$ and MKP1-MacKO mice fed a chow diet.

**Supplemental Figure 4.** Reduced white adipocyte size in MKP1-MacKO mice fed a chow diet.

**Supplemental Figure 5.** Metabolic calorimetry in HFD-fed MKP1-MacKO mice.

**Supplemental Figure 6.** Reduced hepatic steatosis and CLS expression in sWAT in HFD-fed MKP1-MacKO.

**Supplemental Figure 7.** Gating strategy for flow cytometry analysis of adipose tissue macrophages (ATMs).

**Supplemental Figure 8.** Gating strategy for sorting adipose tissue macrophages (ATMs) for scRNA-seq analysis.

**Supplemental Figure 9.** Single-cell RNA-sequencing uncovers an altered immunometabolic landscape of ATMs in high fat diet-fed MKP1 macrophage-deficient mice.

**Supplemental Figure 10.** Single-cell RNA-seq analysis using 2D GAGA embeddings of 3D PHATE.

**Supplemental Figure 11.** Top ten signature genes generated by 2D GAGA embeddings.

**Supplemental Figure 12.** Kinetic reprogramming of ATM transcriptional trajectories.

**A**

| Cell type | Gene | Avg_log2FC | p_val_adj |
|---|---|---|---|
| IM | DUSP2 | -1.2382965 | 1.9047E-10 |
| IM | DUSP1 | -0.5563120 | 5.9577E-07 |
| PVM | DUSP2 | -0.9171507 | 2.6408E-19 |
| Mo-1 | DUSP14 | -2.3355329 | 1.5321E-13 |
| Mo-1 | DUSP2 | -1.9153476 | 4.2797E-80 |
| Mo-1 | DUSP1 | -1.0342814 | 5.4290E-60 |
| Mo-1 | DUSP12 | -0.7888741 | 9.4129E-11 |
| Mo-1 | DUSP10 | -0.5862717 | 1.0856E-17 |
| Mo-1 | DUSP8 | -0.5805050 | 1.3662E-05 |
| Neu | DUSP2 | -1.5145549 | 0.02089911 |
| Neu | DUSP1 | -0.9466366 | 4.6169E-14 |
| LAM | DUSP2 | -1.7575552 | 5.1413E-07 |
| LAM | DUSP1 | -0.9371781 | 5.7914E-07 |
| ncMO | DUSP2 | -1.4593718 | 0.02487638 |
| ncMO | DUSP1 | -0.7372789 | 0.00130521 |

IM: Inflammatory macrophages
PVM: Perivascular macrophages
Mo-1: Circulating monocytes 1
Neu: Neutrophils
LAM: Lipid-associated macrophages
ncMo: Non-classic monocytes
Mo-2: Circulating monocytes 2

**Keys:**

**(A)** The *DUSPs* listed in the table met the significance criteria (|avg_log2FC| < 0.5 and adjusted p-value < 0.05).

**(B)** The volcano plots show top 3 differentially espressed *DUSPs* identified by comparing Healthy vs. Obese samples. Blue dots represent genes upregulated in Obese samples (avg_log2FC < −0.5), while red dots represent genes downregulated in Obese samples (avg_log2FC > 0.5). Genes that did not meet the significance criteria are shown in black.

**B**

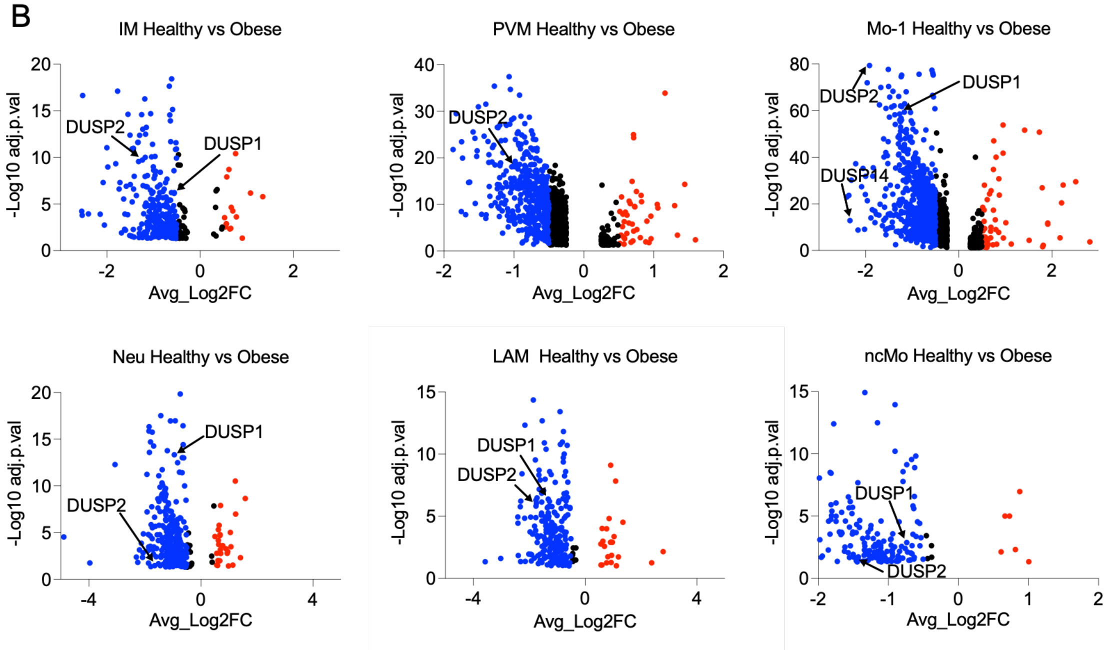



**Supplemental Figure 1. *DUSP1* is the predominantly *DUSP* upregulated in macrophages from obese human white adipose tissue.** Analysis of a scRNA-seq dataset (GSE156110) derived from the subcutaneous adipose tissue (sAT) of healthy and obese individuals. (**A**) Differentially expressed *DUSP* family members in macrophage subpopulations between healthy and obese sAT. The *DUSPs* listed in the table met the significance criteria (|avg_log2FC| < 0.5 and adjusted p-value < 0.05). (**B**) Volcano plots displaying the top 3 differentially expressed *DUSPs* by comparing healthy vs. obese samples. Blue dots represent genes upregulated in Obese samples (avg_log2FC < −0.5), while red dots represent genes downregulated in Obese samples (avg_log2FC > 0.5). Genes that did not meet the significance criteria are shown in black.

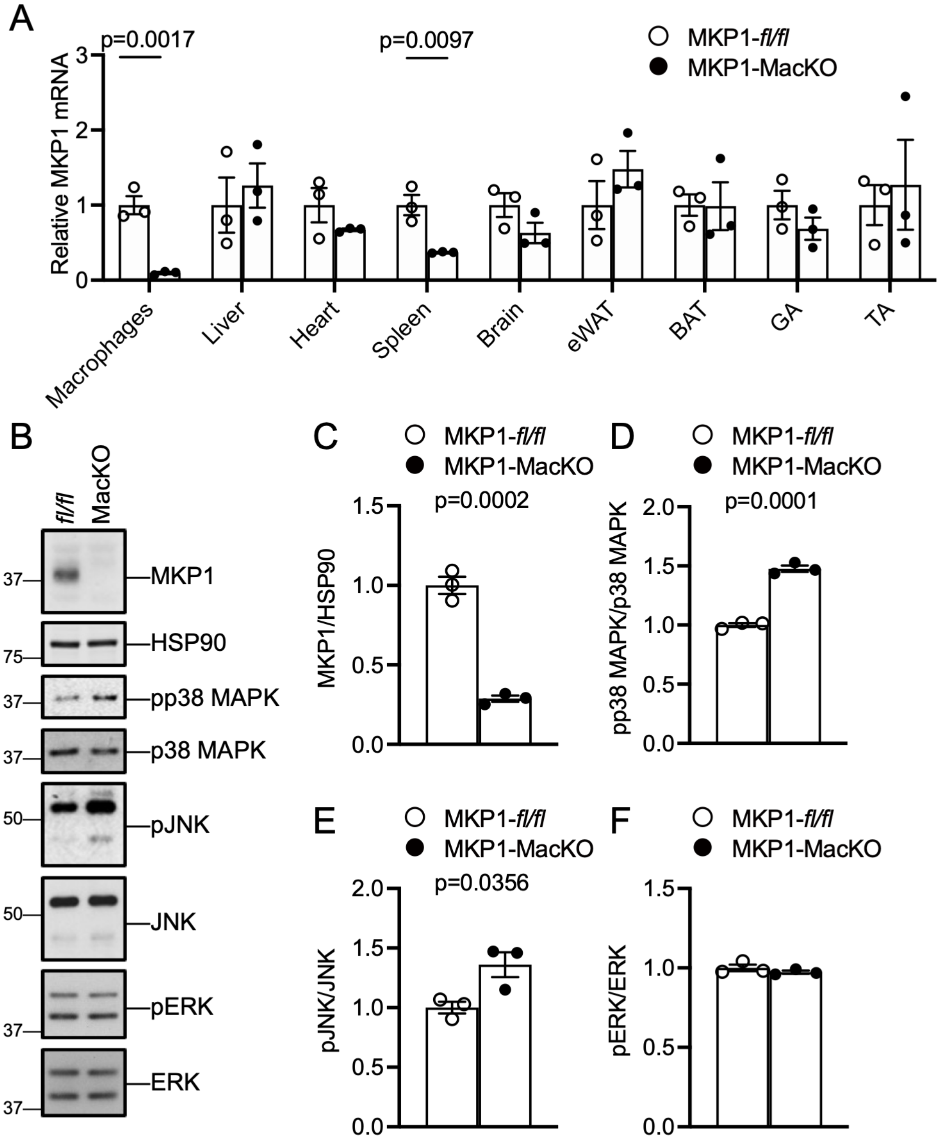


**Supplemental Figure 2. Characterization of macrophage-specific MKP1 knockout mice.** (**A**) *Dusp1* mRNA expression in bone marrow-derived macrophages (BMDMs) and various tissues from at 8-week-old $Mkp1^{fl/fl}$ and MKP1-MacKO mice. **(B)** Immunoblot analysis of MKP1 and its loading control HSP90, as well as phosphorylated and total MAPKs in vitro cultured BMDMs. **(C–F)** Densitometric quantification of immunoblots shown in (**B**). Data in **(C–F)** are presented as mean ± SEM from 3 mice per genotype. p-values were determined by unpaired Student’s t-test.

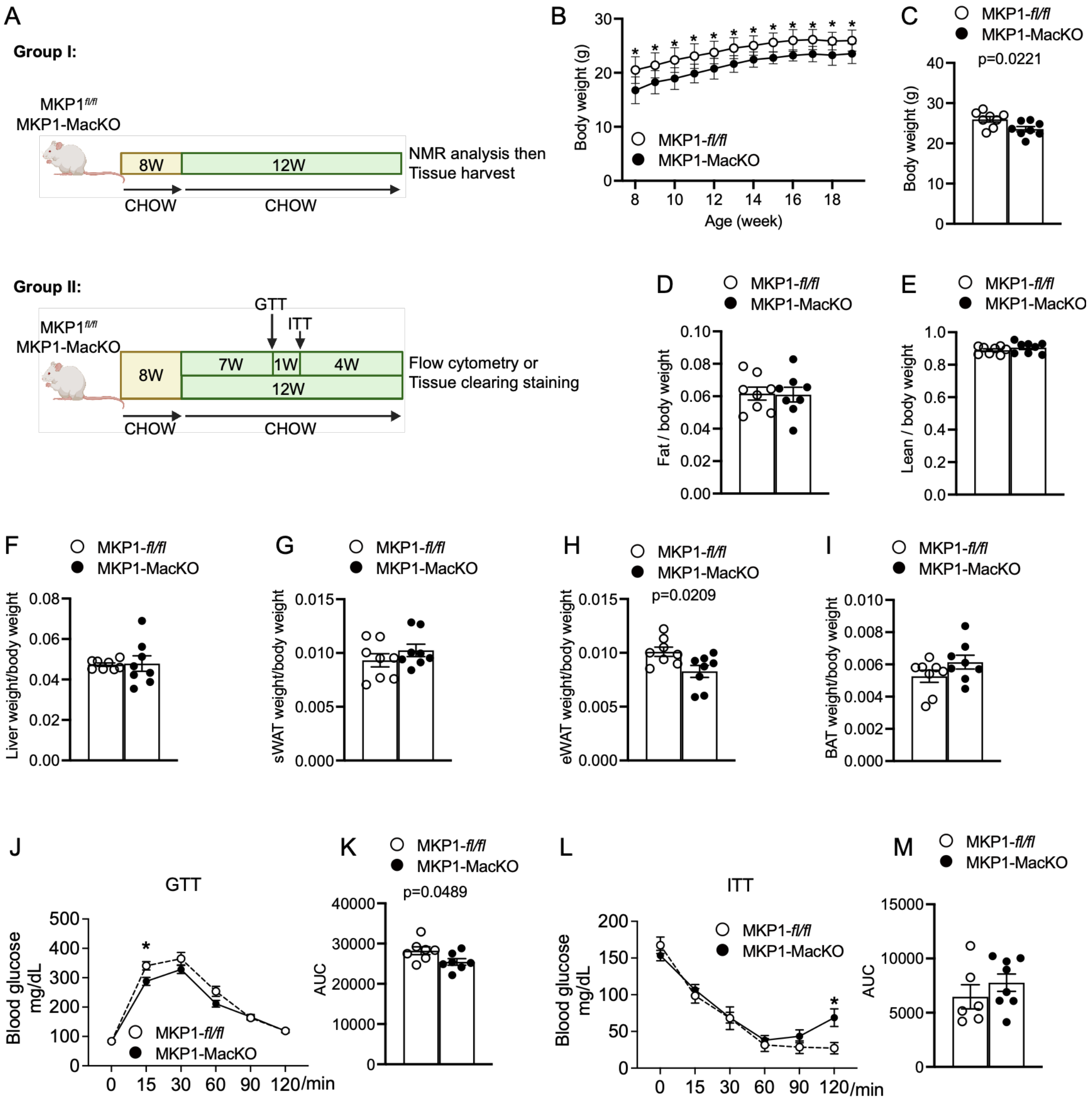


**Supplemental Figure 3. Characterization of $Mkp1^{fl/fl}$ and MKP1-MacKO mice fed a chow diet.** (**A**) Schematic representation of experimental protocol for mice fed a chow diet. (**B**) Growth curve of male $Mkp1^{fl/fl}$ and MKP1-MacKO mice from 8 to 19 weeks of age, with body weight recorded weekly. (**C**) Body weight at 19 weeks of age after chow diet feeding. (**D** and **E**) Body composition at 19 weeks of age, shown as (**D**) fat mass/body weight ratio and (**E**) lean mass/body weight ratio, measured by NMR analysis. (**F–I**) Organ weight-to-body weight ratios at 19 weeks of age, including (**F**) liver, (**G**) subcutaneous white adipose tissue (sWAT), (**H**) epididymal white adipose tissue (eWAT), and (**I**) brown adipose tissue (BAT). Data in (**B–I**) are presented as mean ± SEM from 8 mice per genotype. (**J**) Glucose tolerance test (GTT) was performed at 15 weeks of age. (**K**) Quantification of the GTT response shown in (**J**), presented as area under the curve (AUC). Data in (**J and K**) are presented as mean ± SEM from 7 mice per genotype. (**L**) Insulin tolerance test (ITT) was performed at 16 weeks of age. (**M**) Quantification of the ITT response shown in (**L**), presented as AUC. Data in (**L and M**) are presented as mean ± SEM from 6 mice for $Mkp1^{fl/fl}$ and 8 mice for MKP1-MacKO. p-values in **(B, J and L)** were calculated using two-way ANOVA; p-values in (**C–I, K** and **M**) were determined by unpaired Student’s t-test. *, represented $p < 0.05$.

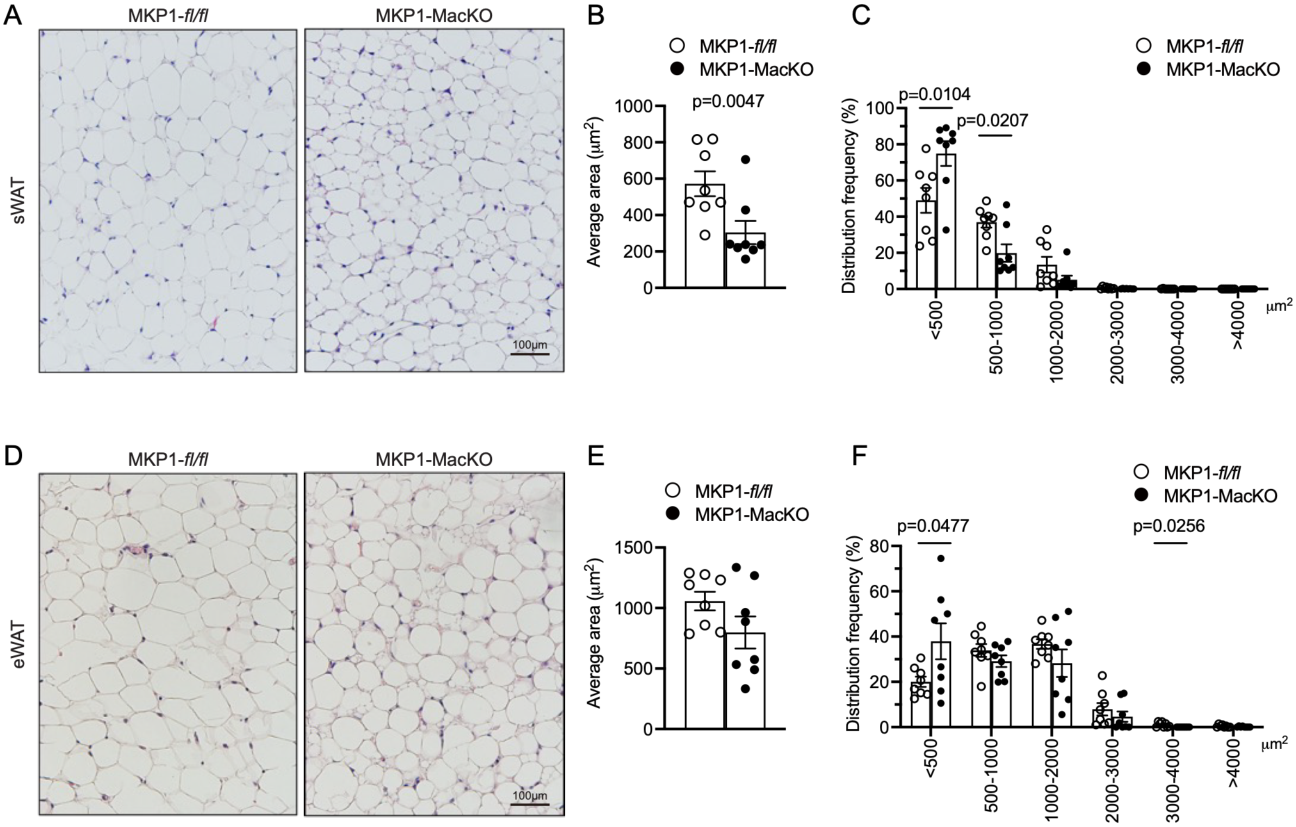


**Supplemental Figure 4. Reduced white adipocyte size in MKP1-MacKO mice fed a chow diet.** White adipose tissue analysis from male $Mkp1^{fl/fl}$ and MKP1-MacKO mice at 19 weeks of age. (**A**) Representative histological images of subcutaneous white adipose tissue (sWAT). (**B**) Mean adipocyte size and (**C**) distribution frequency of adipocyte sizes quantified from images in (**A**). (**D**) Representative histological images of epididymal white adipose tissue (eWAT). (**E**) Mean adipocyte size and (**F**) distribution frequency of adipocyte sizes quantified from images in (**D**). Data in (**B, C, E** and **F**) are presented as mean ± SEM based on measurements from three images per mouse with 8 mice per genotype. p-values in (**B, C, E** and **F**) were determined by Mann-Whitney test.

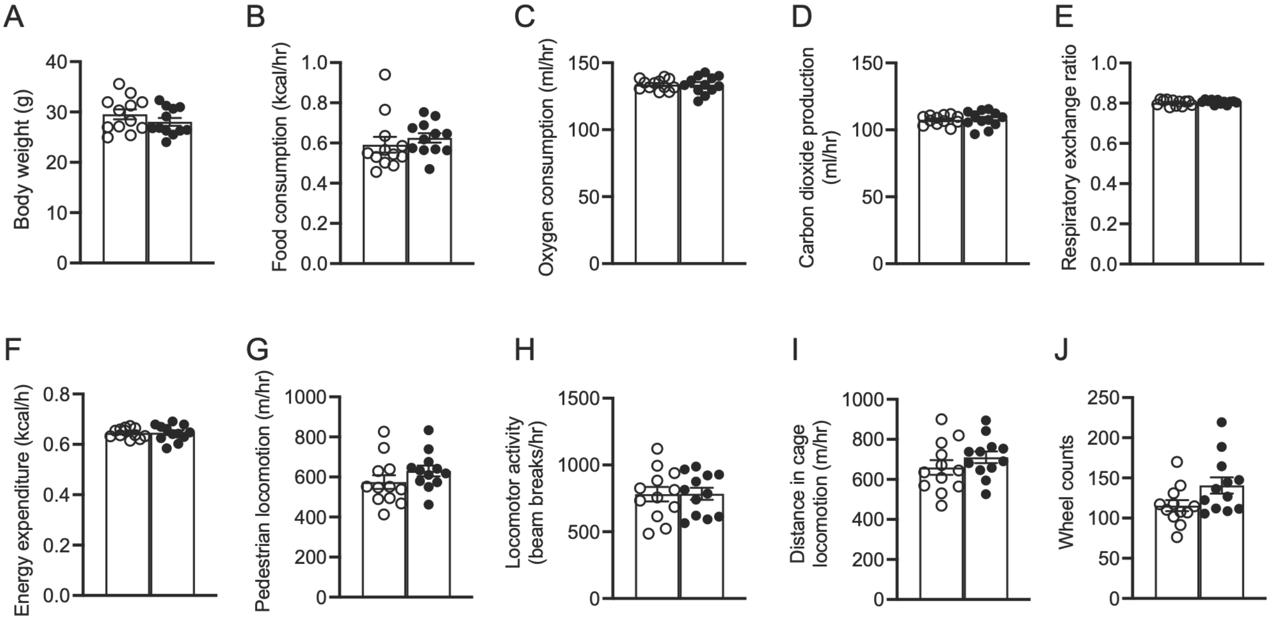



**Supplemental Figure 5. Metabolic calorimetry in HFD-fed MKP1-MacKO mice.** Metabolic parameters of male $Mkp1^{fl/fl}$ and MKP1-MacKO mice fed a HFD for 6 weeks, starting at 8 weeks of age, (**A**) body weight, (**B**) food consumption, (**C**) oxygen consumption ($VO_2$), (**D**) carbon dioxide production ($VCO_2$), (**E**) mean respiratory exchange ratio, (**F**) mean energy expenditure, (**G**) pedestrian locomotion, (**H**) locomotor activity, (**I**) distance in cage locomotion, and (**J**) wheel counts. Data are presented as mean ± SEM from 12 mice per genotype. p-values in (**A, C-J**) were determined by unpaired Student’s t-test. p-values in **(B)** were determined by Mann-Whitney test.

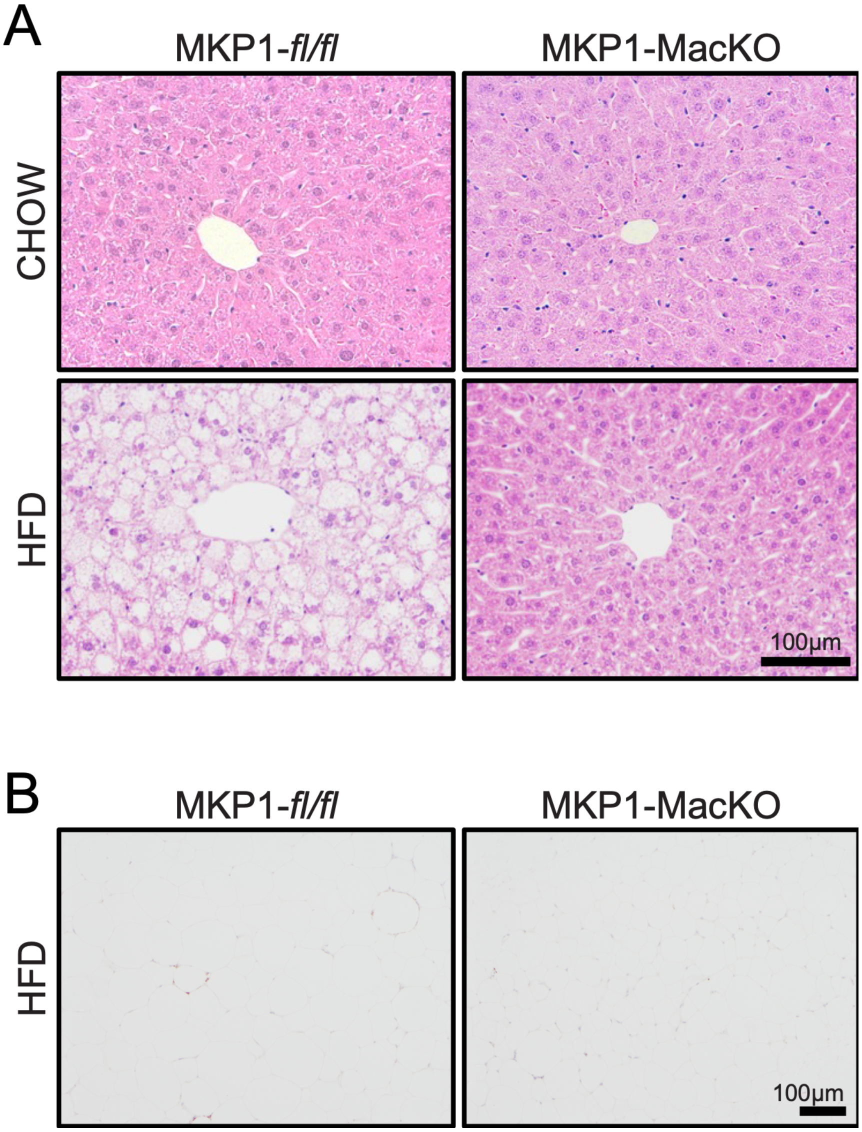


**Supplemental Figure 6. Reduced hepatic steatosis and CLS expression in sWAT in HFD-fed MKP1-MacKO.** (**A**) Representative histological images of liver tissue from 19-week-old chow- mice and high-fat diet (HFD) fed $Mkp1^{fl/fl}$ and MKP1-MacKO mice for 12 weeks starting at 8 weeks of age. (**B**) Representative immunohistochemical staining of CD68 in sWAT sections from $Mkp1^{fl/fl}$ and MKP1-MacKO mice fed HFD. Scale bars = 100 μm.

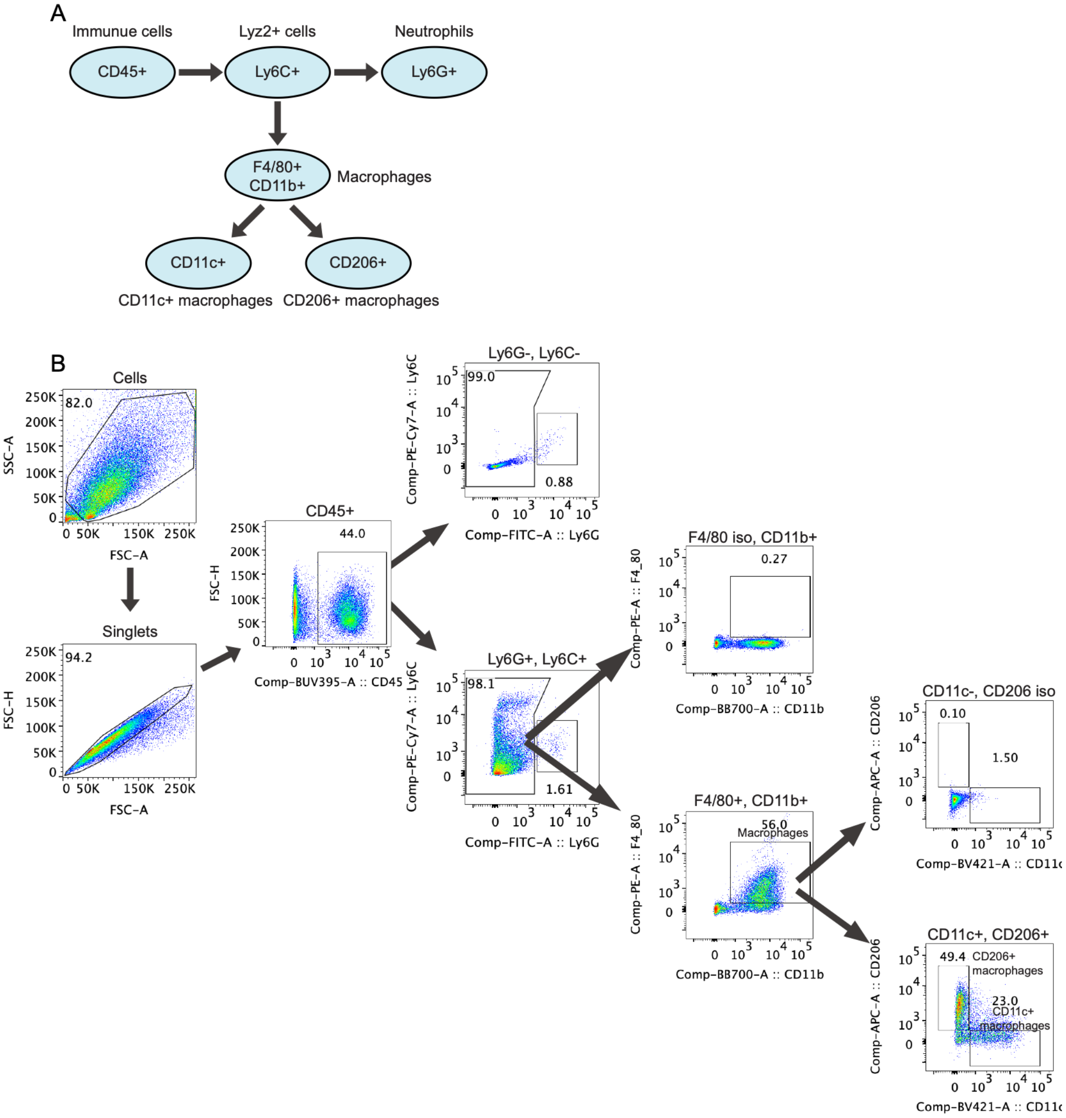


**Supplemental Figure 7. Gating strategy for flow cytometry analysis of adipose tissue macrophages (ATMs).** (**A**) Schematic diagram illustrating the gating strategy used to identify ATMs. (**B**) Representative flow cytometry plots demonstrating the applied gating strategy. Cells were first gated based on FSC-A and SSC-A to exclude debris, followed by selection of singlets using FSC-A versus FSC-H. $CD45^+$ cells were identified as immune cells. Neutrophils were defined as $Ly6G^+$ populations, while macrophages were identified as $CD11b^+F4/80^+$ double-positive cells. Finally, distinct macrophage subpopulations were distinguished by gating on $CD11c^+$ and $CD206^+$ expression, respectively.

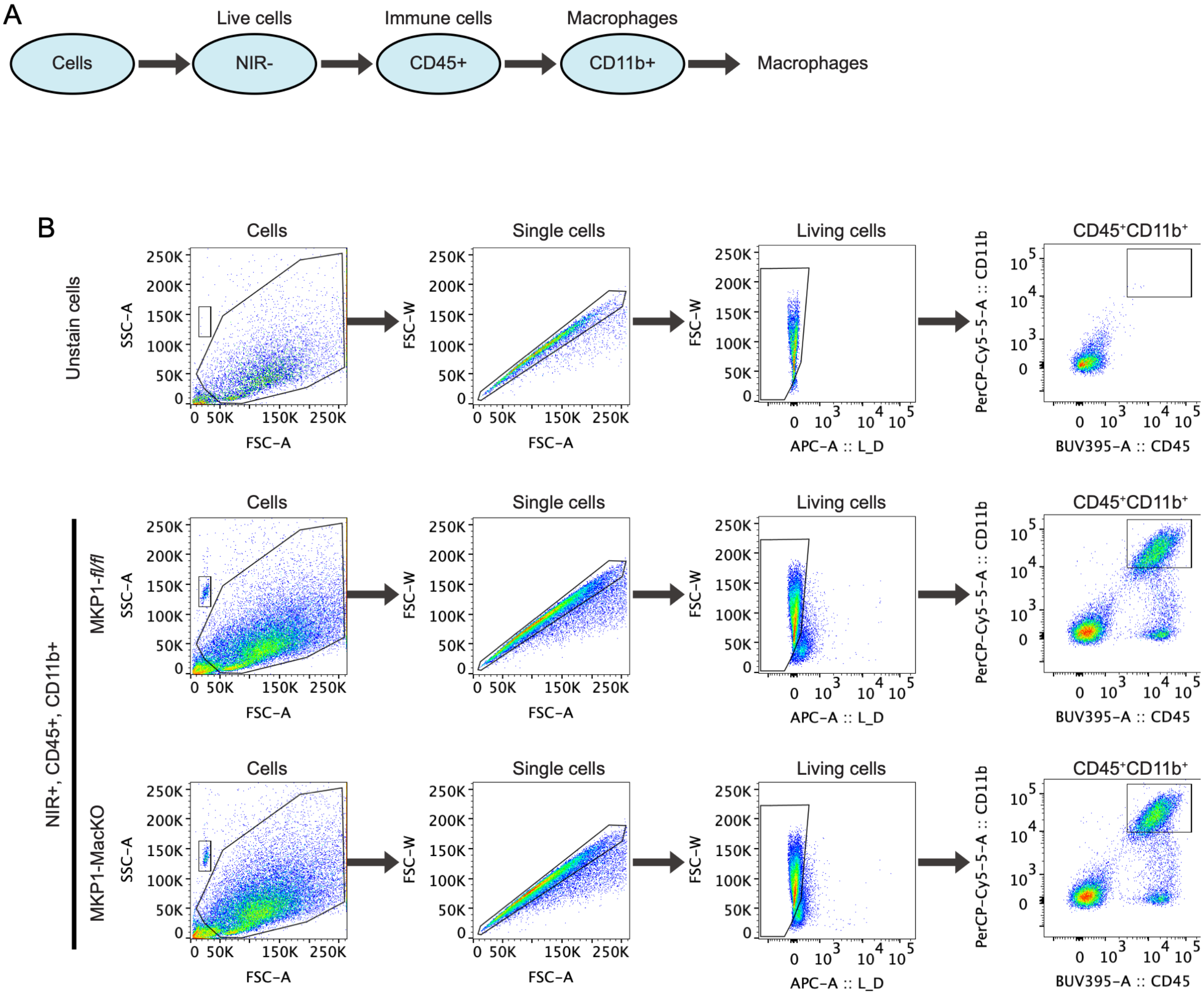


**Supplemental Figure 8. Gating strategy for sorting adipose tissue macrophages (ATMs) for scRNA-seq analysis.** (**A**) Schematic diagram illustrating the flow cytometry gating strategy used to isolate ATMs for scRNA-seq. (**B**) Representative flow cytometry plots showing the gating procedure. Cells were initially gated by FSC-A and SSC-A to exclude debris, followed by singlet selection using FSC-A versus FSC-W. Live cells were identified as NIR-positive, and macrophages were defined as $CD45^+$ $CD11b^+$ double-positive cells.

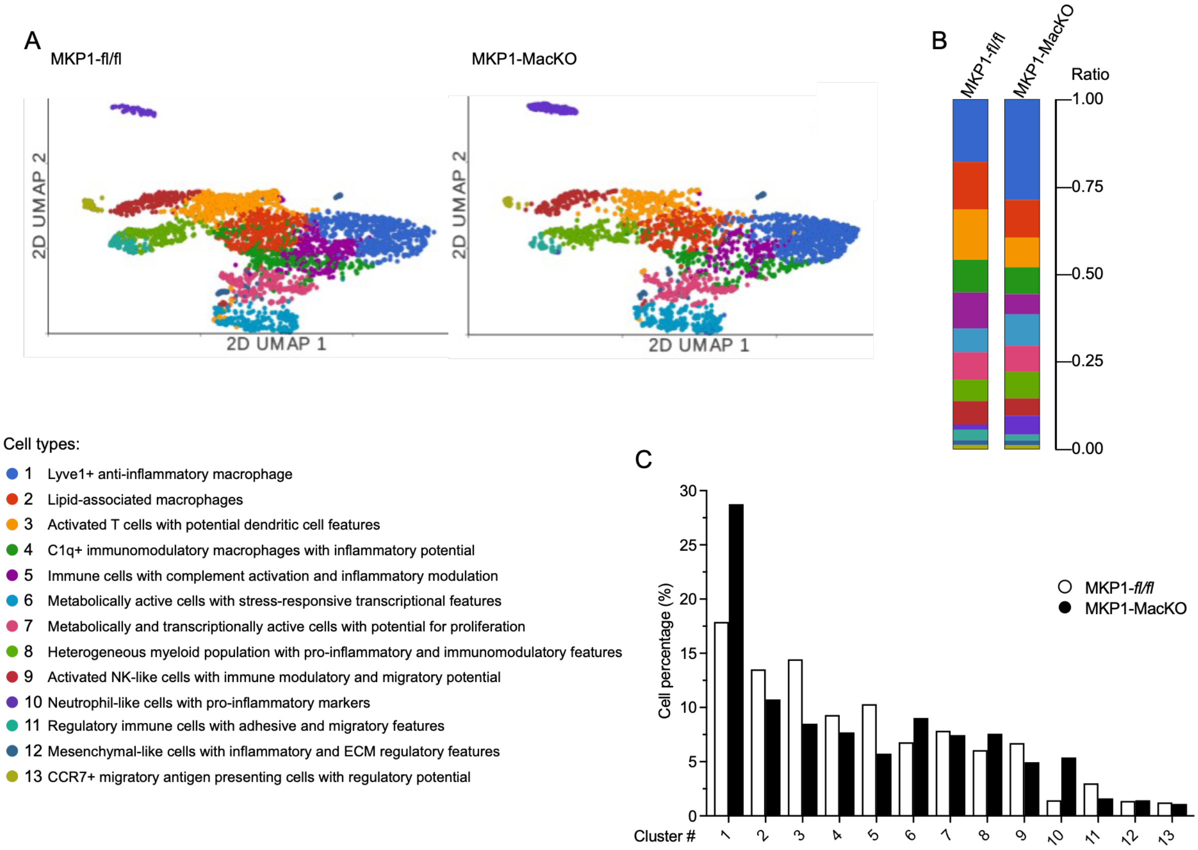


**Supplemental Figure 9. Single-cell RNA-sequencing uncovers an altered immunometabolic landscape of ATMs in high fat diet-fed MKP1 macrophage-deficient mice.** scRNA-seq analysis was performed using Partek Flow. (**A**) UMAP visualization of live $CD45^+$ $CD11b^+$ myeloid cells isolated from the eWAT of HFD-fed $Mkp^{fl/fl}$ and MKP1-MacKO mice. (**B**) Proportional distribution of the identified ATM sub-populations across both genotypes. (**C**) Quantitative comparison of the relative abundance of specific macrophage clusters between $Mkp^{fl/fl}$ and MKP1-MacKO mice.

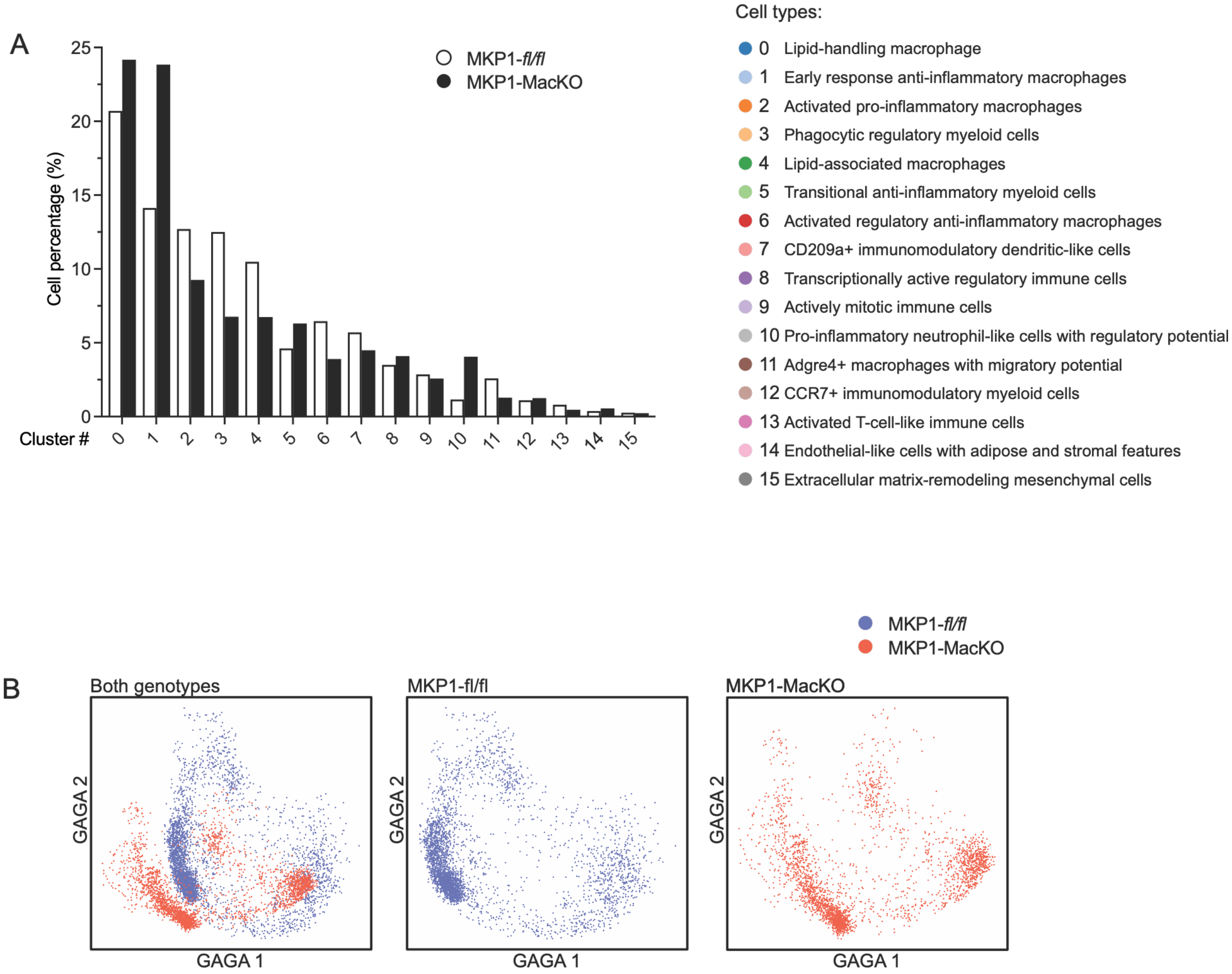


**Supplemental Figure 10. Single-cell RNA-seq analysis using 2D GAGA embeddings of 3D PHATE.** (**A**) Proportional distribution of major macrophage-centric populations identified via 2D GAGA embeddings. (**B**) 2D GAGA embeddings of a 3D PHATE (potential of heat-diffusion for affinity-based transition embedding) manifold derived from live $CD45^{+}$ $CD11b^{+}$ cells sorted from the eWAT of HFD-fed $Mkp^{fl/fl}$ and MKP1-MacKO mice, grouped by genotype.

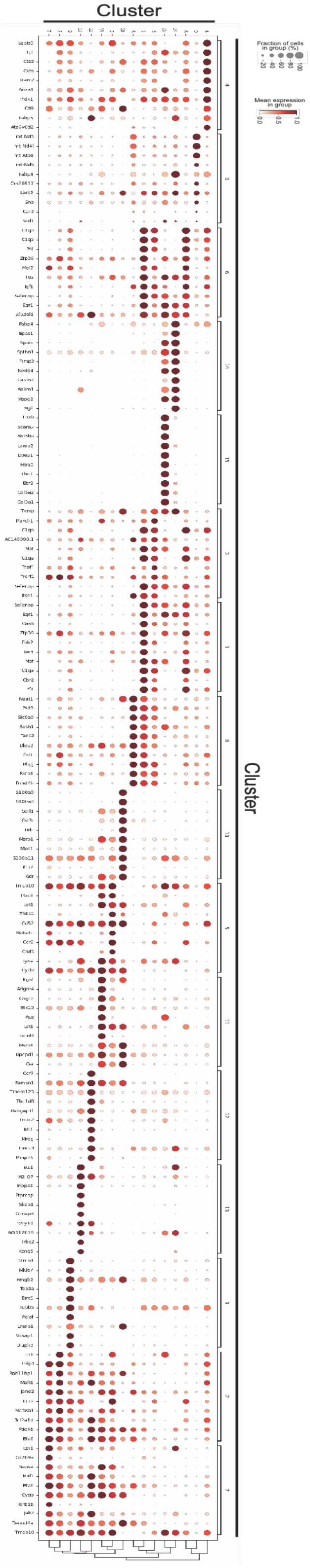


<u>Cluster cell type classification:</u>

0 Lipid-handling macrophage
1 Early response anti-inflammatory macrophages
2 Activated pro-inflammatory macrophages
3 Phagocytic regulatory myeloid cells
4 Lipid-associated macrophages
5 Transitional anti-inflammatory myeloid cells
6 Activated regulatory anti-inflammatory macrophages
7 CD209a+ immunomodulatory dendritic-like cells
8 Transcriptionally active regulatory immune cells
9 Actively mitotic immune cells
11 Adgre4+ macrophages with migratory potential
12 CCR7+ immunomodulatory myeloid cells
13 Activated T-cell-like immune cells
14 Endothelial-like cells with adipose and stromal features
15 Extracellular matrix-remodeling mesenchymal cells

**Supplemental Figure 11. Top ten signature genes generated by 2D GAGA embeddings.** Bubble plot of the top ten signature genes characterizing each of the 16 clusters.

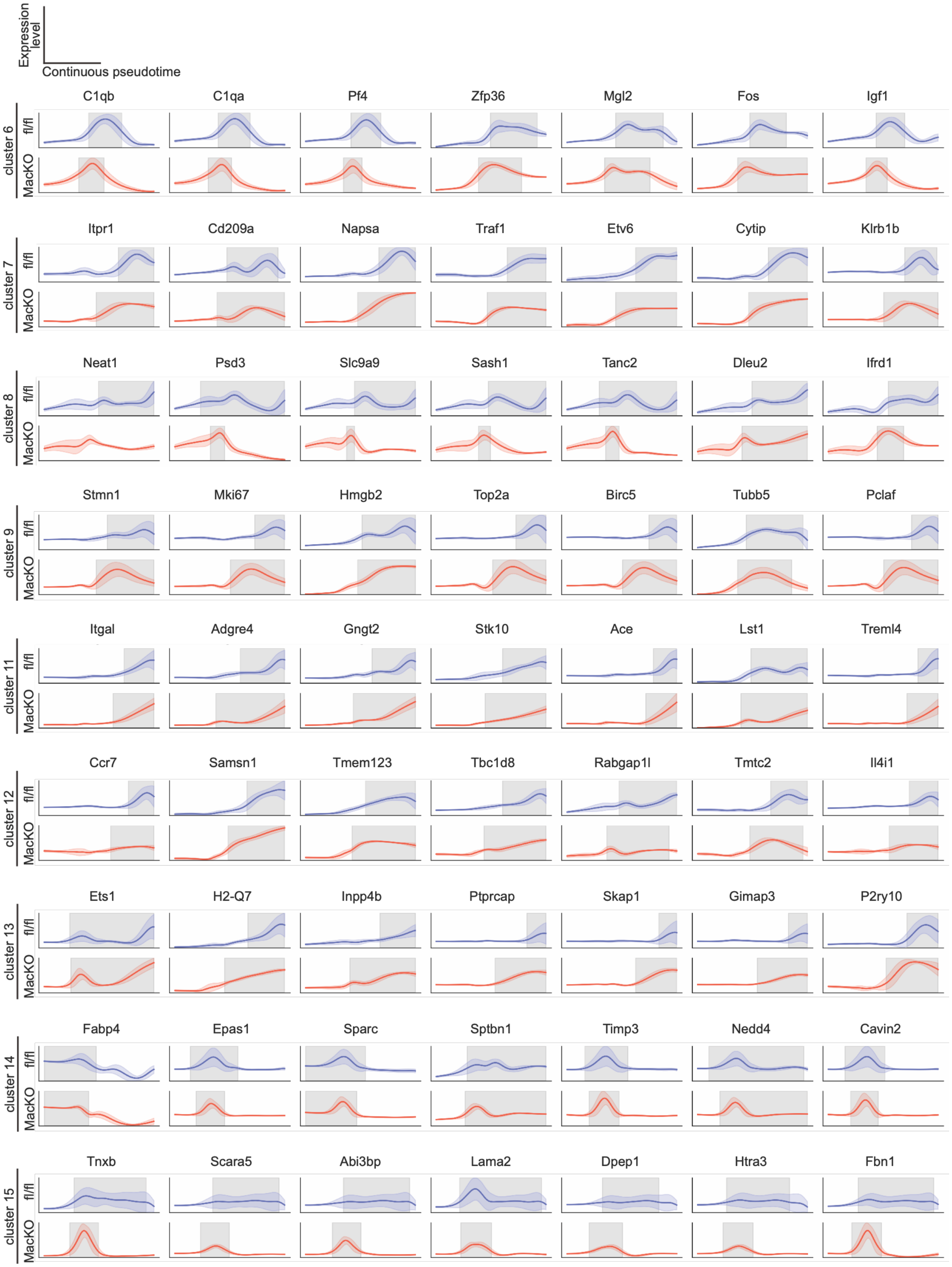


**Supplemental Figure 12. Kinetic reprogramming of ATM transcriptional trajectories.** Gene expression kinetics of cluster-specific signature genes as a function of continuous pseudotime . The solid lines represent mean expression levels; horizontal shaded areas indicate peak expression windows; and vertical shaded regions denote cell-to-cell transcriptional variation (heterogeneity) within each cluster.

**Supplemental Video 1.** Representative videos of eWAT from $Mkp1^{fl/fl}$ mice fed either a chow diet (left panel) or HFD (right panel) fed mice, visualized using the Adipo-Clear whole-tissue clearing method to show the spatial distribution of MKP1 (red) and CD68 (green). Videos were generated using Imaris software.

**Supplemental Video 2.** Representative videos of eWAT from $Mkp1^{fl/fl}$ (left panel) and MKP1-MacKO mice (right panel) fed an HFD, visualized using the Adipo-Clear whole-tissue clearing method to show the spatial distribution of MKP1 (red) and CD68 (green). Videos were generated using Imaris software.
